# SutR is a ROS-responsive repressor of the sulfate assimilatory pathway in *Leptospira*

**DOI:** 10.64898/2026.12.21.775317

**Authors:** Killian Coullin, Anne-Emmanuelle Roux, Samuel Garcia Huete, Nadeem Khan, Rania Ouazahrou, Marc Monot, Frédéric J. Veyrier, Mathieu Picardeau, Nadia Benaroudj

## Abstract

Reactive oxygen species (ROS) pose a universal challenge to living organisms, yet bacteria have diversified strategies to withstand them. *Leptospira*, a genus that includes both saprophytes and pathogens, offers a model to explore how adaptation to oxidative stress follows the evolution of pathogenicity. Here, we reveal divergent antioxidant strategies between the saprophytic model *Leptospira biflexa* and the pathogenic model *Leptospira interrogans*. We show that *L. biflexa* induces the superoxide dismutase SodB, the catalase KatG and the alkyl hydroperoxide reductase AhpC2 to confer ROS tolerance. This contrasts with the oxidative stress response of *L. interrogans* that relies mainly on the periplasmic catalase KatE to efficiently eliminate exogenous hydrogen peroxide. Despite these differences, both species upregulate the assimilatory sulfate reduction pathway upon oxidative stress, indicating a conserved mechanism that likely helps restoring the cysteine pool required for redox balance. We identify SutR as the key ROS-responsive repressor controlling the ROS-triggered upregulation of this pathway. Phylogenetic analyses indicate that SutR is ancestral to *Leptospira* and highly conserved among *Leptospira* species. Deletion of *sutR* in *L. biflexa* impairs tolerance to the superoxide-generating compound paraquat and to the thiol-specific oxidant diamide. In *E. coli*, loss of *sutR* increases sensitivity to hydrogen peroxide, indicating a broadly conserved role of SutR in tolerance to ROS. Together, these findings reveal that while pathogenic and saprophytic *Leptospira* deploy different ROS-scavenging strategies, they share SutR as a central and conserved regulator for fine tuning redox homeostasis, thereby linking sulfur metabolism and oxidative stress in this genus.

**Importance:** Reactive oxygen species (ROS) are an inevitable challenge faced by bacteria in the environment and in their hosts, yet how different bacterial lineages adapt to oxidants remains poorly understood. *Leptospira* provides a unique bacterial model to investigate this question as this genus includes free-living saprophytes and pathogenic host-adapted species. We show that the saprophytic and pathogenic *Leptospira* rely on different catalase, peroxidase, and superoxide dismutase to eliminate ROS, but both species engage the sulfur assimilation pathway in response to oxidative stress, revealing a conserved strategy for maintaining redox balance. We identify SutR as a key regulator connecting sulfur metabolism to oxidative stress and demonstrate that its loss compromises tolerance to ROS in both *Leptospira* and *Escherichia coli*, two distant bacterial lineages. These findings highlight that while antioxidant enzymatic defenses have diversified according to leptospiral lifestyles, an evolutionarily conserved ancestral mechanism of redox homeostasis was retained to adapt to oxidative stress.

## Introduction

Ever since the Great Oxidation Event (GOE) marked the increase in atmospheric oxygen about 2.4 billion years ago, organisms have evolved adaptation to oxic environment. Inherent to such environment is the accumulation of reactive oxygen species (ROS), such as superoxide anion (^•^O_2_^-^), hydrogen peroxide (H_2_O_2_), and hydroxyl radical (^•^OH), as inevitable byproducts of oxygen metabolism which lead to lethal oxidative stress when present in high concentration (1). ^•^O_2_^-^ oxidizes biomolecules and inactivates vital enzymes (2). H_2_O_2_ is more stable and less reactive, but can react with ferrous iron through the Fenton reaction and produce the highly reactive ^•^OH (3). To prevent oxidative stress damage, bacteria use scavenging enzymes that allow the rapid elimination of ROS. ^•^O_2_^-^ is converted into H_2_O_2_ by superoxide dismutases or reductases, then H_2_O_2_ is eliminated by catalases and peroxidases (4, 5). Catalases are enzymes that catalyze the dismutation of two H_2_O_2_ molecules into H_2_O and O_2_. Peroxidases reduce H_2_O_2_ into H_2_O but can also reduce alkyl peroxides into alcohols. Oxidative stress is a ubiquitous challenge for aerobic bacteria, which is why most of them encode multiple ROS scavenging enzymes (5).

*Leptospira* are thin, helical-shaped and aerobic bacteria of the *Spirochaetes* phylum. The *Leptospira* genus is composed of 74 species that are phylogenetically divided in two clades, S and P (6–9).The S clade is subdivided in two subclades S1 and S2 and exclusively comprises free-living saprophytes found in freshwater and soil. The P clade is likewise subdivided in two subclades P1 and P2. The P1 subclade encompasses the highly virulent pathogenic *Leptospira* species (P1+ species) (10), responsible for the zoonotic disease leptospirosis. Pathogenic *Leptospira* colonize kidneys of asymptomatic reservoir hosts, mainly rodents, and are shed in the environment through the urine of infected animals. Like many mammals, humans can be infected by contact of abraded skin or mucous with water and soil contaminated with infected urine. Following entry into the host, *Leptospira* can cross the endothelial barrier and enter the bloodstream, then disseminate in the body and colonize organs including liver and kidneys. The symptoms of leptospirosis are highly variable, going from flu-like symptoms to multi-visceral failure (11). Around 1 million severe cases and 60,000 deaths are estimated worldwide each year, with the highest disease incidence in tropical and sub-tropical countries (12).

The oxidative stress response has been thoroughly characterized in pathogenic *Leptospira* (13–18). Pathogenic *Leptospira* possess a periplasmic catalase KatE, which is highly expressed in P1+ species compared to other *Leptospira* species (17), and which is essential for H_2_O_2_ reduction and virulence in the model *L. interrogans* (13, 14). Two other H_2_O_2_ scavenging enzymes have been described in *L. interrogans*: the alkyl hydroperoxide reductase AhpC1 and the cytochrome C peroxidase CCPA, both highly upregulated during oxidative stress and required for tolerance to oxidants (14, 19). Surprisingly, neither superoxide dismutase nor reductase was identified in pathogenic *Leptospira* species (18, 20). We have recently shown that the common ancestor of *Leptospira* most likely encoded a superoxide dismutase, SodB, that was later lost in the P clade species of the *Leptospira* genus but retained in the saprophytic species of the S clade (18). The transcriptional response to superoxide stress in these naturally SOD-deficient bacterial species was characterized by an upregulation of the assimilatory sulfate reduction pathway. Moreover, the addition of sulfate was shown to protect *L. interrogans* grown in the presence of superoxide and it was proposed that the assimilatory sulfate reduction pathway contributed to the restoration of the cysteine pool necessary to maintain the redox homeostasis.

In addition to the absence of any ^•^O_2_^-^ scavenging enzyme in pathogenic *Leptospira* species, other differences in the repertoire of oxidative stress-related factors have been reported between pathogenic and saprophytic *Leptospira* species. No catalase activity could be detected in saprophytes whereas these species exhibited a higher peroxidase activity compared to pathogens (20). Genomic analyses revealed that saprophytes indeed encode additional peroxidase systems compared to pathogens, *i.e*. AhpC2 and AhpF, but also a catalase KatG (3). However, the adaptation of saprophytic *Leptospira* to oxidative stress and the role of these ROS-scavenging enzymes in this adaptation have not been investigated.

Here, we have determined the oxidative stress response of the saprophytic model *L. biflexa*. We performed transcriptomic analyses of *L. biflexa* under multiple oxidative stress conditions and compared its oxidative stress response with that of the pathogenic model *L. interrogans.* Our findings show that this response is drastically different and that most of the genes involved in the oxidative stress response of *L. biflexa* are either absent or expressed differently in *L. interrogans*. Notably, the saprophyte-specific catalase KatG and peroxidase AhpC2F are required for the tolerance of the saprophytic species to ROS. On the other hand, we found that the assimilatory sulfate reduction pathway is one of the few common up-regulated pathways during paraquat stress between the two *Leptospira* models. We further demonstrate that the expression of this pathway is controlled by a new ROS-responsive transcription factor named SutR. SutR represses the assimilatory sulfate reduction pathway in absence of oxidants, and this repression is alleviated during paraquat stress. Phylogenetic analyses revealed that SutR is an ancestral and highly conserved regulator across the *Leptospira* genus. We also demonstrated that SutR contributes to the tolerance to oxidative stress in *Leptospira* and in *Escherichia coli*, indicating that the link between SutR and the adaptation to oxidative stress extends beyond the *Leptospira* genus.

## Results

### Transcriptional response of the saprophytic model *L. biflexa* to oxidative stress

To decipher the transcriptomic response to oxidative stress in saprophytic *Leptospira* from the S clade, we exposed *L. biflexa* to several doses of H_2_O_2_ (1-50 µM) or paraquat (25 and 50 µM), a superoxide-producing compound. All oxidant concentrations used were non-lethal and retained around 100% of leptospiral survival, except 50 µM H_2_O_2_ that led to a dramatic decrease in leptospiral survival (0.60% of survival) (Figure S1A).

RNA sequencing analyses in *L. biflexa* exposed to increasing concentrations of oxidants indicated that 19 to 2294 and 148 to 220 genes were differentially expressed (with |Log2FC|>1 and padj<0.05) in H_2_O_2_– and paraquat-treated leptospires, respectively (Figure S1B, Table S1).

Clusters of Orthologous Groups (COG) analyses indicated that, upon exposure to 1-10 µM H_2_O_2_ or to 25-50 µM paraquat, most up-regulated genes belonged to the inorganic ion transport and metabolism and posttranslational modification, protein turnover, chaperones COGs. Most down-regulated genes belonged to the inorganic ion transport and metabolism, and energy production and conversion COGs (Figures S2A and S3). Exposure to 50 µM H_2_O_2_ led to the upregulation of genes belonging to at least 7 categories, including the transcription and signal transduction mechanisms COGs. In the same condition, most down-regulated genes belonged to the translation, ribosomal structure and biogenesis, replication, recombination and modification, energy production and conversion, nucleotide transport and metabolism, and coenzyme transport and metabolism COGs (Figure S2B). Therefore, while low non-lethal doses of ROS led to deregulation of genes involved in a restricted number of pathways, exposure of lethal dose of H_2_O_2_ triggered a massive and pleiotropic genetic deregulation, very likely targeting genes that might not be specific to oxidative stress.

Global comparison of genes that were differentially expressed in at least one of the doses of ROS used, excluding the 50 µM H_2_O_2_ condition due to its putative non specificity to oxidative stress (as stated above), indicated that, for most of the DEGs, a dose effect could be observed with increasing concentration of H_2_O_2_ or PQ (Figure 1). In addition, no opposing changes of expression were observed between the two different oxidants, although some genes were only differentially expressed with one or the other ROS. Among them, several genes predicted to be involved in nitrogen metabolism, including genes encoding an ammonium transporter AmtB2 (LEPBIa2408), a nitrogen-regulatory protein GlnK (LEPBIa2407), nitrate and nitrite reductases NarB and NirD (LEPBIa2764 and LEPBIa2767, respectively), and a nitrite extrusion protein NarK (LEPBIa2771), are upregulated with sublethal concentrations of H_2_O_2_ but not with PQ (Table S1). On the contrary, many other genes, involved in sulfur or iron and heme metabolism, are differentially expressed with PQ but not with sublethal concentrations of H_2_O_2_ (Figure 1).

**Figure 1.**
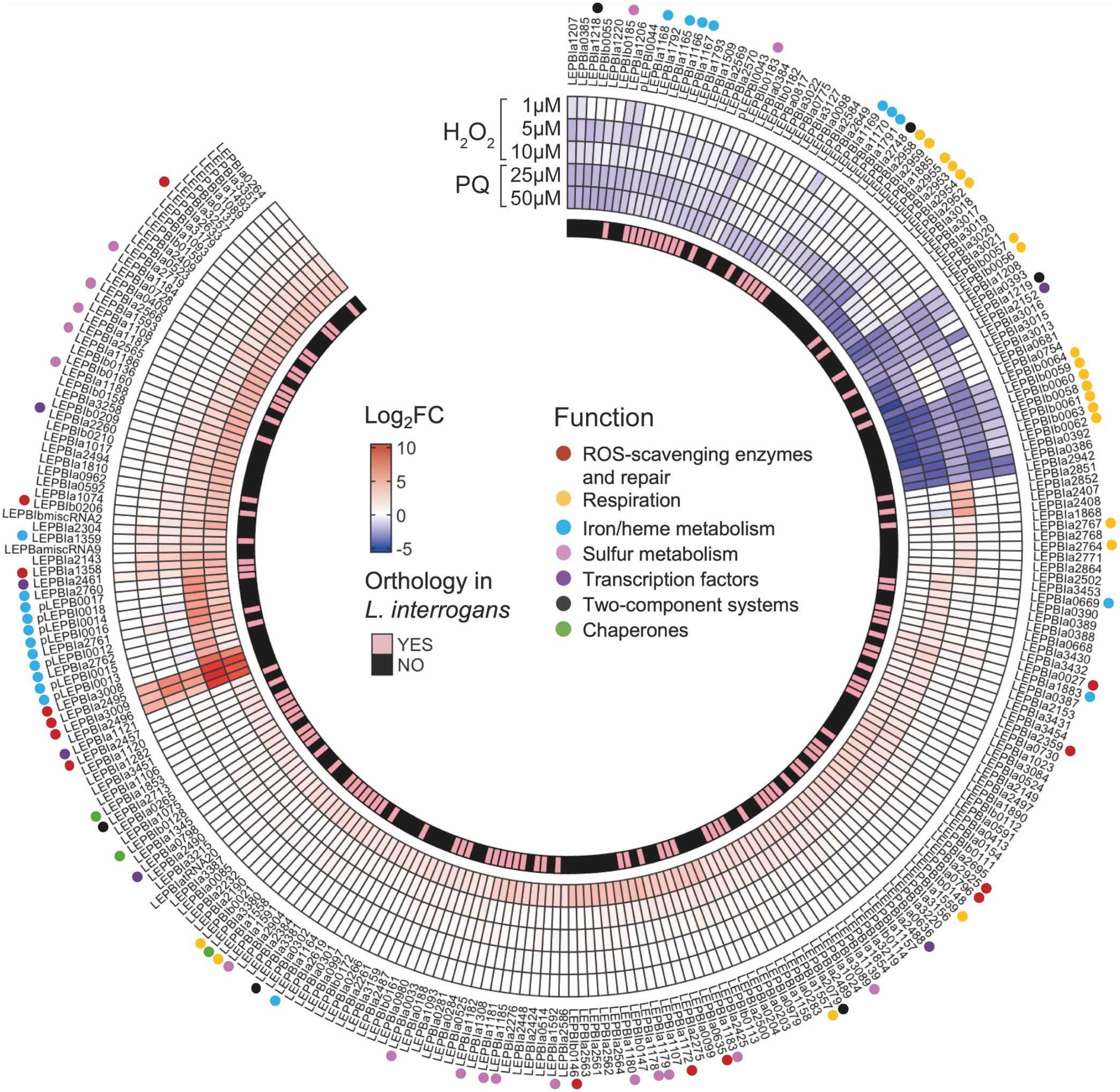
Global transcriptional response to oxidative stress in *L. biflexa*. Circular heat map of differentially expressed genes (DEGs) in at least one of the 5 non-lethal oxidative stress conditions (1, 5 and 10 µM H_2_O_2_ or 25 and 50 µM paraquat (PQ), see the Materials and Methods section for the duration of exposure). Differential expression is expressed as Log_2_FC with a gradient color from blue to red indicating low to high values. Gene nomenclature and functional classifications of DEGs (indicated by colored dots) are according to their annotation in MaGe on MicroScope platform (https://mage.genoscope.cns.fr) (45). Orthology in the pathogenic species *L. interrogans* serovar Manilae strain L495 is indicated in pink (presence) and black (absence).

### ROS-scavenging enzymes are the most up-regulated genes during oxidative stress in *L. biflexa*

In all tested conditions, *katG* (LEPBIa2495), encoding a catalase-peroxidase, the downstream ORF (LEPBIa2496), encoding a putative high-potential iron-sulfur protein involved in electron transfer, as well as *ahpC2* (LEPBIa3009), encoding an alkyl hydroperoxide reductase, were among the most up-regulated genes (Figure S4). Their maximal induction was observed with 25 µM PQ, with high Log_2_FC values (9.19, 9.16 and 9.78, respectively) (Figure 2A, Table S2). *KatG* and *ahpC2* genes were deleted by allelic exchange in *L. biflexa,* and the phenotype of the mutant strains was assessed by comparing their ability to grow in presence of ROS with that of the wild-type strain. Both mutant strains did not have any growth defect in EMJH, but they exhibited a growth delay in the presence of PQ, demonstrating their functional contribution to oxidative stress resistance in *L. biflexa*. However, only *katG* inactivation mutant showed a growth delay with 100 µM H_2_O_2_, indicating a more prominent role of the catalase KatG in detoxification of exogenous H_2_O_2_ (Figure 2B).

**Figure 2.**
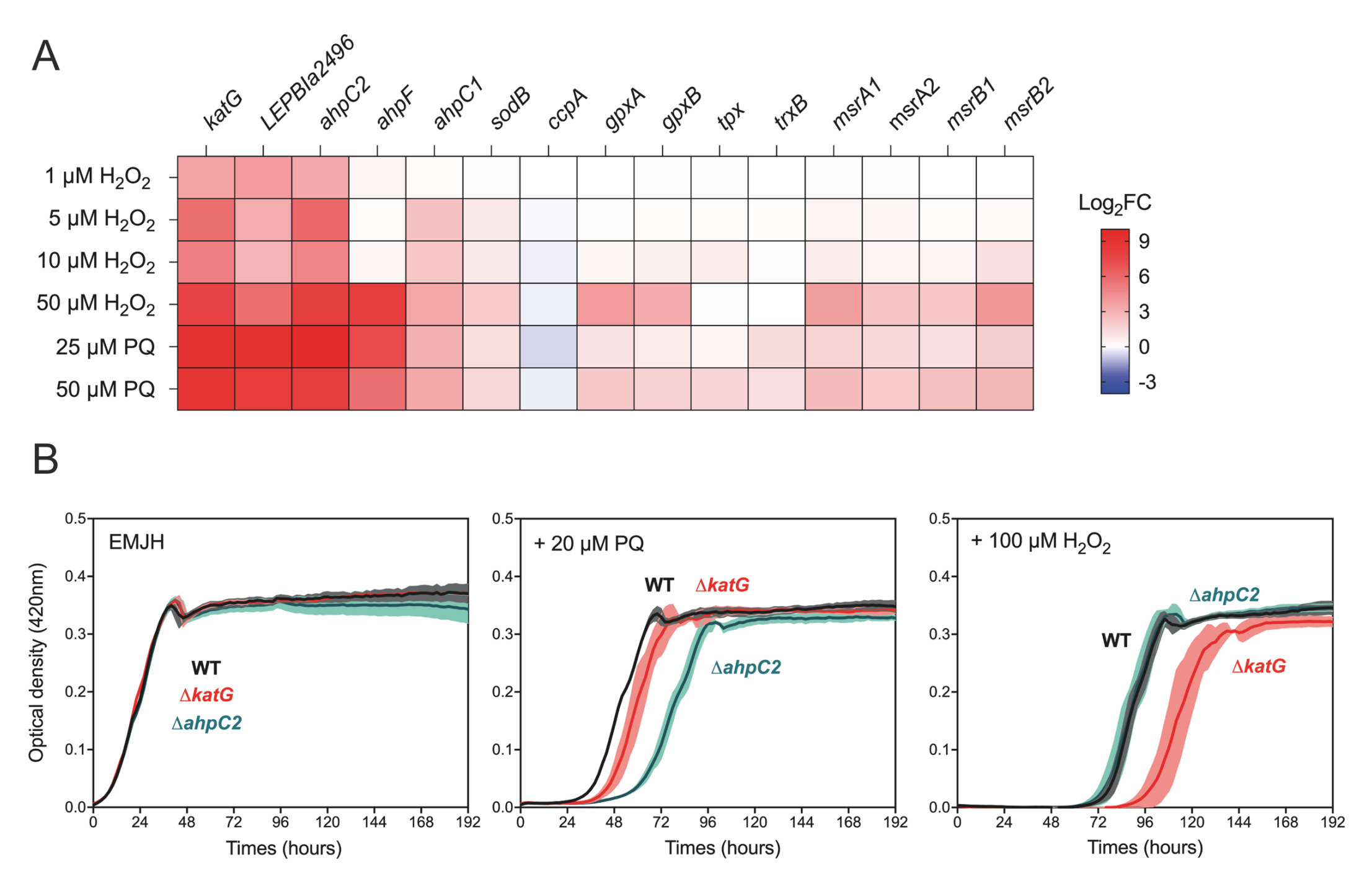
ROS-scavenging enzymes are the most up-regulated factors during oxidative stress in *L. biflexa*. (A) Heat map of differential expression (expressed as Log_2_FC) of genes encoding the catalase KatG, LEPBIa2496, the peroxidases CCPA, GpxA, GpxB, Tpx, AhpC1, AhpC2 and its putative reductase AhpF, the superoxide dismutase SodB and the methionine sulfoxide reductases MsrA1, MsrA2, MsrB1 and MsrB2 in *L. biflexa* upon exposure to the indicated concentrations of H_2_O_2_ and paraquat (PQ). Each ROS-exposed condition is compared to the untreated control condition. The color gradient from blue to red indicates low to high Log_2_FC values. Log_2_FC and p-adjusted values are indicated in Table S2. (B) Growth of *L. biflexa* WT (black line), Δ*katG* (red line) and Δ*ahpC2* (green line) mutants in EMJH in the absence or presence of 20 µM paraquat (PQ) or 100 µM H_2_O_2_. Growth was assessed by measure of the optical density at 420 nm in a 96-well plate. Data are one replicate (mean of 3 technical replicates) representative of 3 three independent biological replicates. Standard deviation is shown as filled area surrounding the curves.

*AhpF* (LEPBIa3008) was also highly upregulated with 50 µM H_2_O_2_ and with PQ. *AhpF* is located just downstream *ahpC2* and encodes a flavoprotein with NADH:disulfide oxidoreductase activity which acts as a reductase of AhpC (21). Another peroxidase-encoding gene, *ahpC1* (LEPBIa1358), was up-regulated in all conditions except with 1 µM H_2_O_2_, and the superoxide dismutase gene *sodB* (LEPBIa0027) was upregulated with paraquat and H_2_O_2_ (Figure 2A, Table S2).

Other genes encoding antioxidant defenses, including glutathione and thiol peroxidases (GpxA, GpxB, Tpx), the thioredoxin reductase TrxB, and methionine sulfoxide reductases (MsrA1, MsrA2, MsrB1 and MsrB2) were upregulated in the presence of paraquat and H_2_O_2_ (Figure 2A, Table S2).

Altogether, these findings indicate that *L. biflexa* responds to oxidative stress by inducing multiple ROS-scavenging factors, and demonstrate the functional contribution of KatG and AhpC2 to *L. biflexa* fitness during oxidative stress.

### Oxidative stress triggers the downregulation of two Cbb3-type oxidases of the electron transfer chain

Among the most down regulated genes upon exposure to all concentrations of H_2_O_2_ and paraquat was the LEPBIb0057-0064 cluster encoding a cytochrome C oxidase complex of the cbb3-type (*ccoSIHGPQON*) (Figure 3A, Figure S5, Table S2). This cytochrome C oxidase complex constitutes a complex IV of the respiratory chain. Genes encoding a nitric oxide reductase complex (LEPBIa2952-2955 (*norDQBC*) and LEPBIa2958-2959 (*norE* and *ctaF*) were also down-regulated but only in the presence of 50 µM H_2_O_2_ or with paraquat (25-50 µM) (Figure 3A, Figure S5, Table S2). Interestingly, no orthologs of these complexes could be found in *L. interrogans* (Figure 1). *Leptospira* spp. possess another cytochrome C oxidase complex, homolog to the Cta complex of *B. subtilis* (encoded by LIMLP_01080-01085, LIMLP_01095-01110, and LIMLP_01375 in *L. interrogans* and by LEPBIa2681-2687 in *L. biflexa*). The LEPBIa2681-2684 and LEPBIa2686-2687 genes (*ctaFEDCAB*) were down-regulated only upon exposure to 50 µM H_2_O_2_ (Figure 3A, Table S2). Therefore, exposure of *L. biflexa* to ROS leads to decreased expression of respiratory chain complexes.

**Figure 3.**
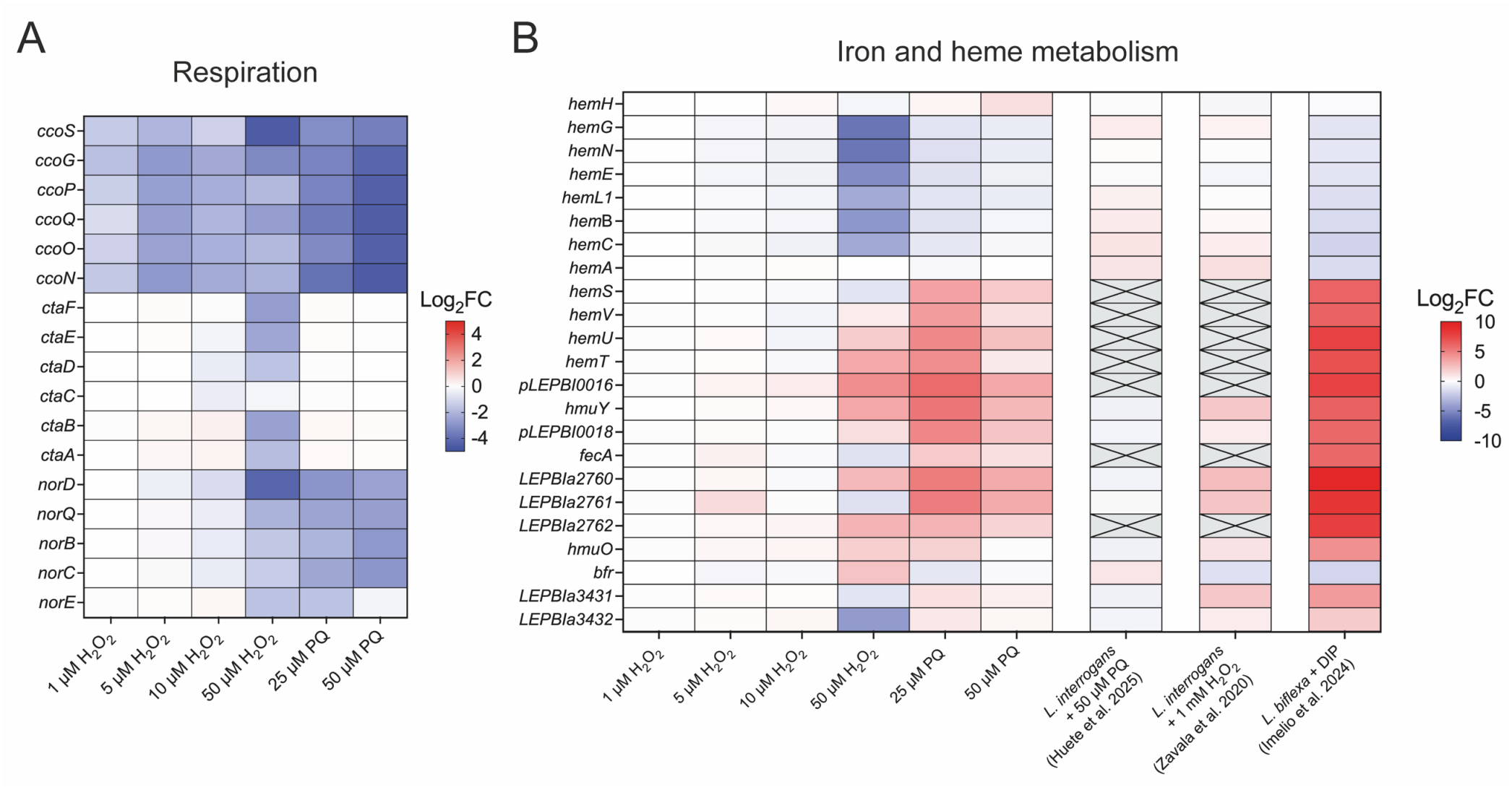
Differential expression of genes related to respiration or iron and heme metabolism during oxidative stress in *L. biflexa*. Heat map of differential expression (expressed as Log_2_FC) of genes encoding Cbb3-type oxidases of the electron transfer chain (A) or of genes related to iron or heme metabolism (B) upon exposure to the indicated concentrations of H_2_O_2_ and paraquat (PQ). Each ROS-exposed condition is compared to the untreated control condition. The color gradient from blue to red indicates low to high Log_2_FC values. Log_2_FC and p-adjusted values are indicated in Table S2. The data of *L. biflexa* in iron-limiting condition (exposure to 35 μM 2,2’-dipyridyl (DIP)) are from Imelio *et al.* (22). The data of *L. interrogans* exposed to 1 mM H_2_O_2_ or 50 µM PQ are from Zavala *et al.* (14) and Huete *et al.* (18), respectively. The absence of ortholog is indicated with a cross mark.

### Regulation of iron and heme metabolism genes by the oxidative stress

Many genes linked to iron or heme metabolism were differentially expressed in *L. biflexa* upon exposures to paraquat or H_2_O_2_ (Figure 3B, Table S2). Genes involved in iron and heme import, such as the *hemSVUT* locus (pLEPBI0012-0015), *hmuYR* (pLEPB0017, pLEPBI0018 and LEPBIa3431-3432), *fecA* (LEPBIa1883), and a TonB dependent transporter (LEPBIa2760-2762) were upregulated in the presence of paraquat (Figure 3B, Figure S6, Table S2).

Most of the genes involved in heme biosynthesis (*hemGNELBC* encoded by LEPBIa1165-1170) exhibited a lower expression when *L. biflexa* were exposed to H_2_O_2_ and paraquat. On the other hands, the genes encoding a heme oxygenase (*hmuO*, LEPBIa0669) were upregulated in the same condition (Figure 3B, Figure S6, Table S2).

Interestingly, these changes in expression of iron– and heme-related genes were not always observed in *L. interrogans* upon exposure to 50 µM PQ (Figure 3B) (18). However, the changes of expression of some homologs in *L. interrogans*, including *hmuY,* LEPBIa2760-61, *hmuO,* and LEPBIa3431-32, were similar with 1mM H_2_O_2_ (14). Also, the transcriptomic profile of the iron– and heme-related genes with PQ in *L. biflexa* was comparable to that of *L. biflexa* exposed to the iron-chelator 2,2’-dipyridyl (DIP) (Figure 3B) (22). Overall, these results indicate that ROS exposure induces the expression of iron– and heme-acquisition systems in *L. biflexa*, in a similar fashion to that observed during iron starvation.

### *L. biflexa* and *L. interrogans* express differently their ROS-scavenging enzymes

*L. interrogans* ortholog of *ccpA*, encoding a Cytochrome C Peroxidase, was one of the most up-regulated genes upon exposure to either H_2_O_2_ or PQ (14, 18). *CcpA* was not differentially expressed in *L. biflexa* in any of the tested conditions (Figure 2A, Table S2). We therefore examined whether this difference in ROS-triggered induction was due to difference in constitutive *ccpA* expression between the two species. The rank of expression of *ccpA* in untreated culture of *L. biflexa* indicated that this gene was the most highly expressed gene compared to the other main ROS-detoxifying enzymes (Figure 4A-B, Table S3). Interestingly, *ccpA* ortholog in untreated culture of *L. interrogans* ranked in the bottom half of the transcriptome (50% least expressed genes). In the presence of 50 µM PQ or 10 µM H_2_O_2_, the *ccpA* rank of expression decreased slightly in *L. biflexa* while it dramatically increased in *L. interrogans* (Figure 4A-B, Table S3) (14, 18). This suggests that *ccpA* is more repressed in *L. interrogans* than in *L. biflexa* without ROS.

**Figure 4.**
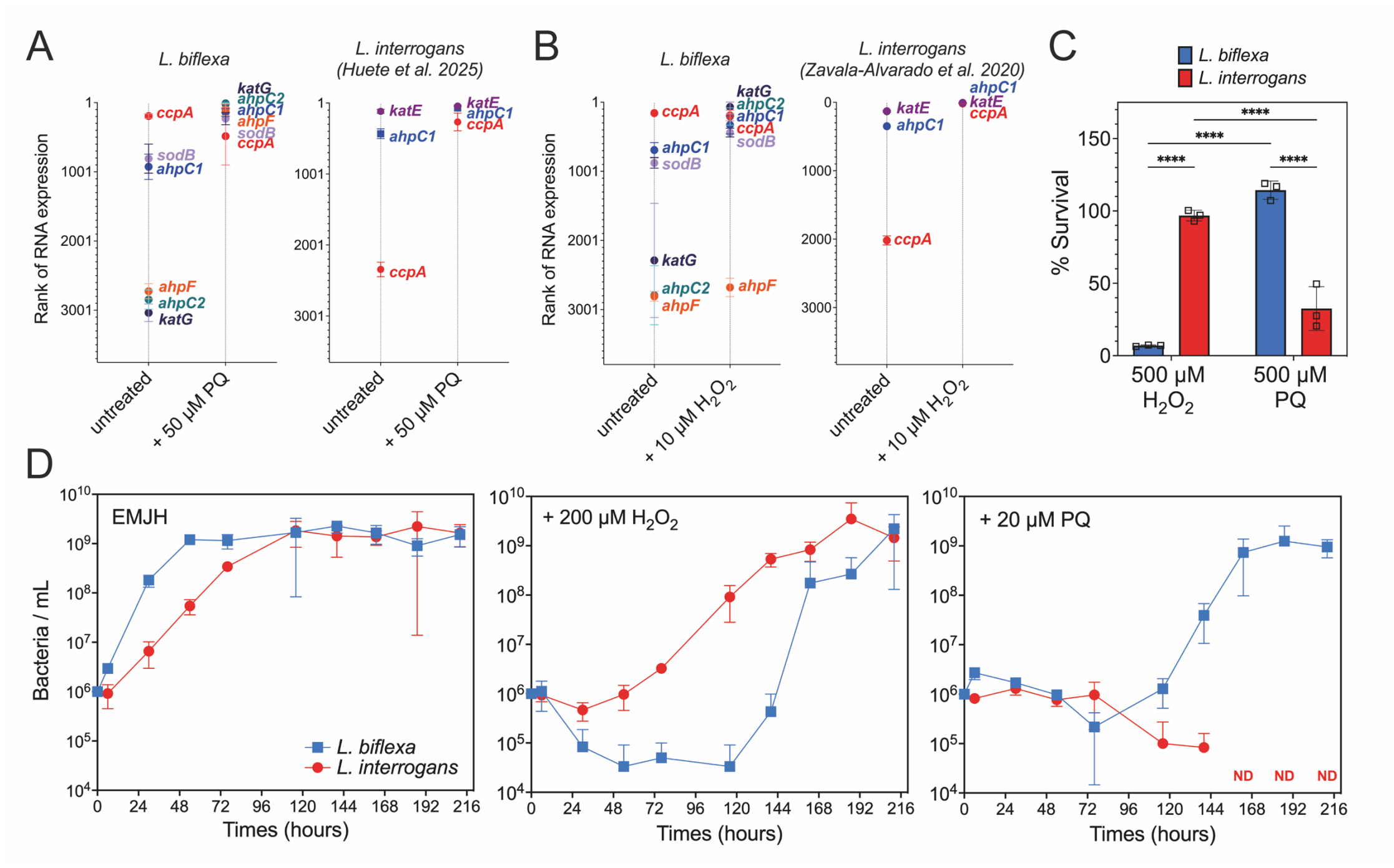
Comparison of expression of ROS-scavenging enzymes and fitness in the presence of ROS in *L. biflexa* and *L. interrogans*. (A) Expression rank of *katG* (encoding a catalase KatG), *katE* (encoding a catalase KatE), *ccpA* (encoding a cytochrome C peroxidase), *ahpC1* and *ahpC2* (encoding alkyl hydroxyperoxidases), *ahpF* (encoding a putative AhpC reductase), *sodB* (encoding a superoxide dismutase) in *L. biflexa* or *L. interrogans* in the absence (untreated control condition) or presence of 50 µM paraquat (PQ). For every gene detected by RNAseq analyses, the normalized read counts were ranked from the most to the lowest abundant. Data are the means and the standard deviations (SD) of 4 biological replicates. The RNASeq of *L. interrogans* upon exposure to 50 µM paraquat is from Huete *et al.* (18). (B) Expression rank of *katG*, *katE*, *ccpA*, *ahpC1*, *ahpC2*, *ahpF* and *sodB* in *L. biflexa* or *L. interrogans* in the absence (untreated) or presence of 10 µM H_2_O_2_. Expression ranks were determined as described in (A). The RNASeq of *L. interrogans* upon exposure to H_2_O_2_ is from Zavala *et al.* (14). (C) Survival of *L. biflexa* (in blue) and *L. interrogans* (in red) upon exposure to 500 µM H_2_O_2_ or PQ for 1 hour. Bacterial viability was determined using the Alamar blue assay as described in the Materials and Methods section. Data are means and SD of 3 independent biological replicates. Statistical analysis was done by a Two-Way Anova test with Fisher’s LSD tests (****, p-value<0.0001). (D) Growth of *L. biflexa* (blue squares) and *L. interrogans* (red circles) in EMJH (left panel), in the presence of 200 µM H_2_O_2_ (middle panel) or 20 µM PQ (right panel). EMJH medium was inoculated at 10^6^ bacteria/mL and growth was assessed by *Leptospira* enumeration using a Petroff-Hausser counting chamber at the indicated time. ND: not detectable. Please note that the detection threshold of the Petroff-Hausser counting chamber is 10^4^ bacteria/mL. Data are means and SD of 3 independent biological replicates.

*AhpC1* and *sodB* were also among the first quartile of the most highly expressed genes in the transcriptome of *L. biflexa* without oxidative stress (Figure 4A-B, Table S3). In contrast, the expression ranks of *katG* and *ahpC2* placed them in the fourth quartile of the transcriptome in the absence of ROS in *L. biflexa*. Exposure to 50 µM PQ led to a significant increase in their rank of expression (Figure 4A, Table S3), making them among the ten most expressed genes in *L. biflexa*. *AhpC2* and *katG* do not have any ortholog in *L. interrogans*. Instead, this species expresses a periplasmic catalase-encoding *katE*. *AhpC1* and *katE* ranked within the first quartile of the transcriptome of *L. interrogans* in the absence of oxidants, and their expression ranks were increased by 10– to 20-folds, in the presence of ROS (Figure 4A, Table S3).

Therefore, not only the repertoire of ROS-scavenging enzymes differs between the pathogenic model *L. interrogans* and the saprophytic model *L. biflexa*, but also they do constitutively express orthologous genes at a different level. While the pathogenic model constitutively expresses a periplasmic catalase KatE and does not possess any superoxide enzymatic removal system, the saprophytic model constitutively expresses the superoxide dismutase-encoding gene *sodB* and the peroxidases *ahpC1* and *ccpA*.

### *L. interrogans* and *L. biflexa* exhibit different tolerance to hydrogen peroxide and superoxide

The differences in the repertoire and expression of ROS-scavenging enzymes between *L. biflexa* and *L. interrogans* suggested different fitness in the presence of superoxide and hydrogen peroxide. We therefore tested the ability of these two species to grow and survive in the presence of H_2_O_2_ and paraquat. As seen in Figure 4C, exposure of *L. biflexa* to 500 µM H_2_O_2_ dramatically reduces its survival to 7% whereas that of *L. interrogans* was barely affected (97% survival). In contrast, *L. biflexa* exhibited 114% survival in the presence of 500 µM paraquat while the survival of *L. interrogans* was reduced to 32%. As expected from their respective doubling time, *L. biflexa* has a higher growth rate than that of *L. interrogans* in EMJH medium in the absence of any ROS (Figure 4D). In the presence of 200 µM H_2_O_2_, *L. biflexa* exhibited a longer latency phase (≈120 hr) compared to that of *L. interrogans* (≈24 hr) (Figure 4D). The addition of 20 µM PQ in the medium culture led to an inhibition of growth for *L. interrogans* whereas *L. biflexa* was able to grow after a latency phase of about 72 hours (Figure 4D). Hence, these results indicate that the fitness of *L. biflexa* and *L. interrogans* is differentially affected by H_2_O_2_ and superoxide, with *L. biflexa* being more adapted to superoxide and *L. interrogans* to H_2_O_2_.

### Pathogenic and saprophytic *Leptospira* model species both upregulate the sulfate assimilatory pathway in response to oxidative stress

To identify conserved ROS-deregulated pathways in *Leptospira* spp., we compared the transcriptomes of *L. biflexa* obtained in the presence of 50 µM paraquat in the present study with that of *L. interrogans* previously published (18). This condition was chosen for the comparison as (i) RNASeq data were available for the two species, and (ii) this condition provided with the highest number of conserved deregulated pathways. Orthology inference was determined between *L. interrogans* and *L. biflexa* (Figure S7) and change of expression of ortholog groups (OGs) in both species after exposure to 50 µM PQ was compared (Figure 5A).

**Figure 5.**
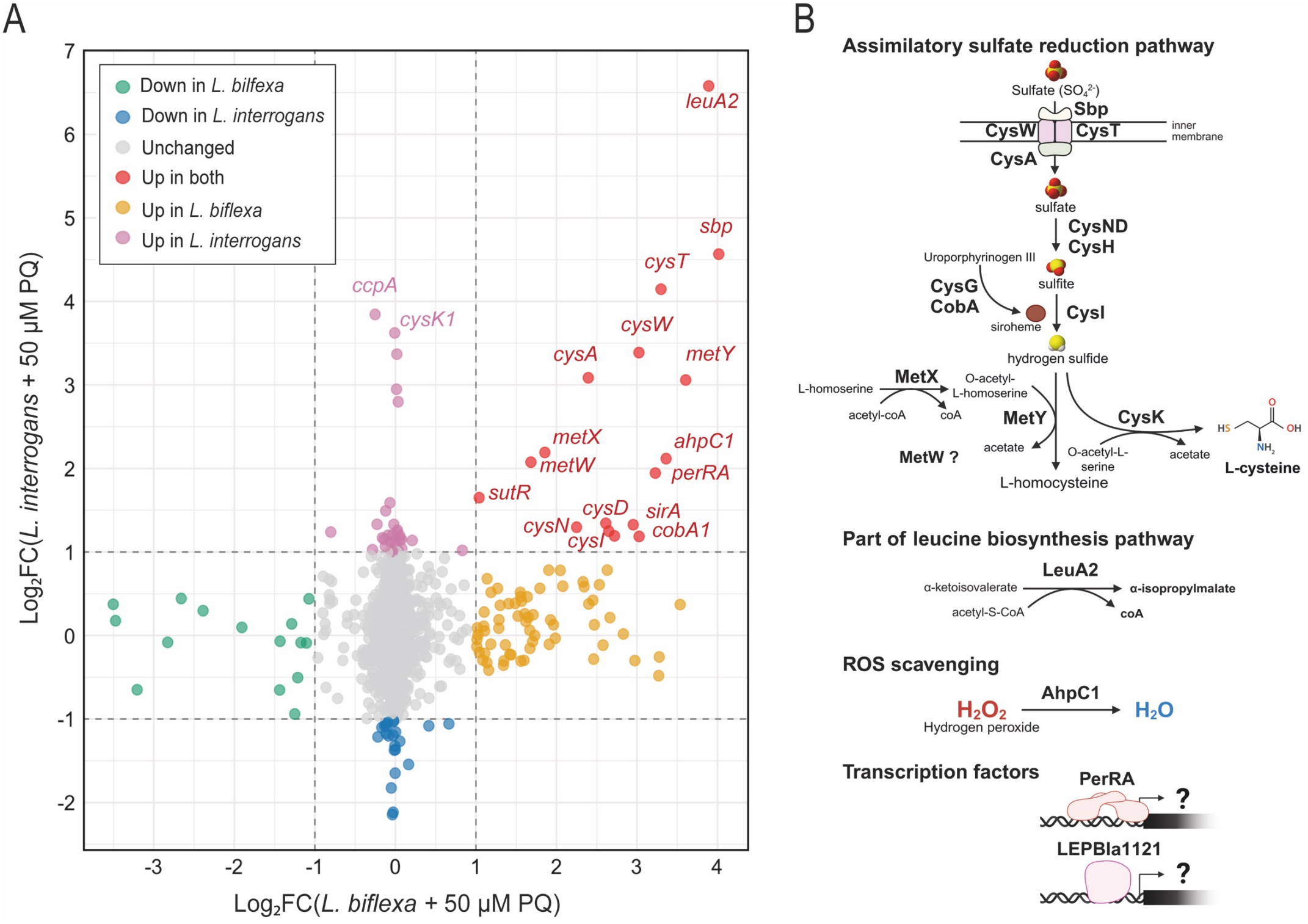
Only a few genes are similarly differentially expressed in *L. biflexa* and *L. interrogans* upon exposure to paraquat. (A) Differential expression (expressed as Log_2_FC) of orthologous genes between *L. biflexa* (x axis) and *L. interrogans* (y axis) upon exposure to 50 µM PQ for one hour (compared to untreated controls). Groups of genes following the same trend were colored as indicated in the legend. Genes of interest were labelled. Log_2_FC and p-adjusted values are indicated in Table S2. (B) Schematic representation of genes products upregulated in both *L. biflexa* and *L. interrogans* with 50 µM PQ. Their role or the enzymatic reaction they are involved into are depicted.

Among the 220 DEGs in *L. biflexa* in this condition, 45 % (*N=*115) did have an ortholog in the *L. interrogans* genome (Figure 1). Most OGs displayed different expression trends between the two species in that condition. 64 and 30 ORFs were up-regulated only in *L. biflexa* and in *L. interrogans*, respectively. 15 and 23 ORFs were down-regulated only in *L. biflexa* and in *L. interrogans*, respectively. Only 16 genes were upregulated (with a Log_2_FC>1) in both *L. biflexa* and *L. interrogans* (Figure 5A). Among them were the isopropyl malate synthase-encoding *leuA2* gene, clusters of genes encoding factors of the sulfate assimilatory reduction pathway (*sbp, cysAWT, cysINDH*, *metWXY*), genes coding for the siroheme biosynthesis (*cysG*/*sirA* and *cobA*), *ahpC1* and the Peroxide Stress Regulator-encoding gene LEPBIa2461, an ortholog of LIMLP_10155 in *L. interrogans* (PerRA) (Figure 5B). Of note, the cysteine synthase encoding gene *cysK1* (LEPBIa1162 in *L. biflexa*) was only upregulated in the pathogen (Figure 5A). However, a second *cysK* homolog (LEPBIa3089), named *cysK2*, present only in *L. biflexa*, was upregulated (Log2FC = 1.54, Table S2).

Another ortholog gene, LEPBIa1121/LIMLP_05600, coding for a transcriptional regulator, was slightly upregulated in both species (Log_2_FC=1.04 and 1.65 in *L. biflexa* and *L. interrogans*, respectively). This gene showed homology with a XRE-type transcription factor named SutR (YdcN), which has only been described in *E. coli* (23).

### *In silico* analysis of SutR from *Leptospira* spp

The protein sequence of LEPBIa1121 encodes a 23.1 kDa protein that shares 34% identity (93% coverage, *e*-value: 1e-33) with *E. coli* YdcN (Figure 6A). Secondary structure analysis and 3D-structure prediction indicate that LEPBIa1121 (SutR*Lb*) is organized in two domains: a N-terminal DNA binding domain with a helix-turn-helix motif (residues 1-85) and a C-terminal Cupin-like domain (PFAM 07883) arranged in two sheet β-barrel (residues 112-201) (Figures 6B and S8). The predicted structures of SutR*Lb* and of its homolog in *L. interrogans* (SutR*Li*) differ from that of *E. coli* SutR YdcN (SutR*Ec*) by a longer N-terminal helix (Figures 6B and S9).

**Figure 6.**
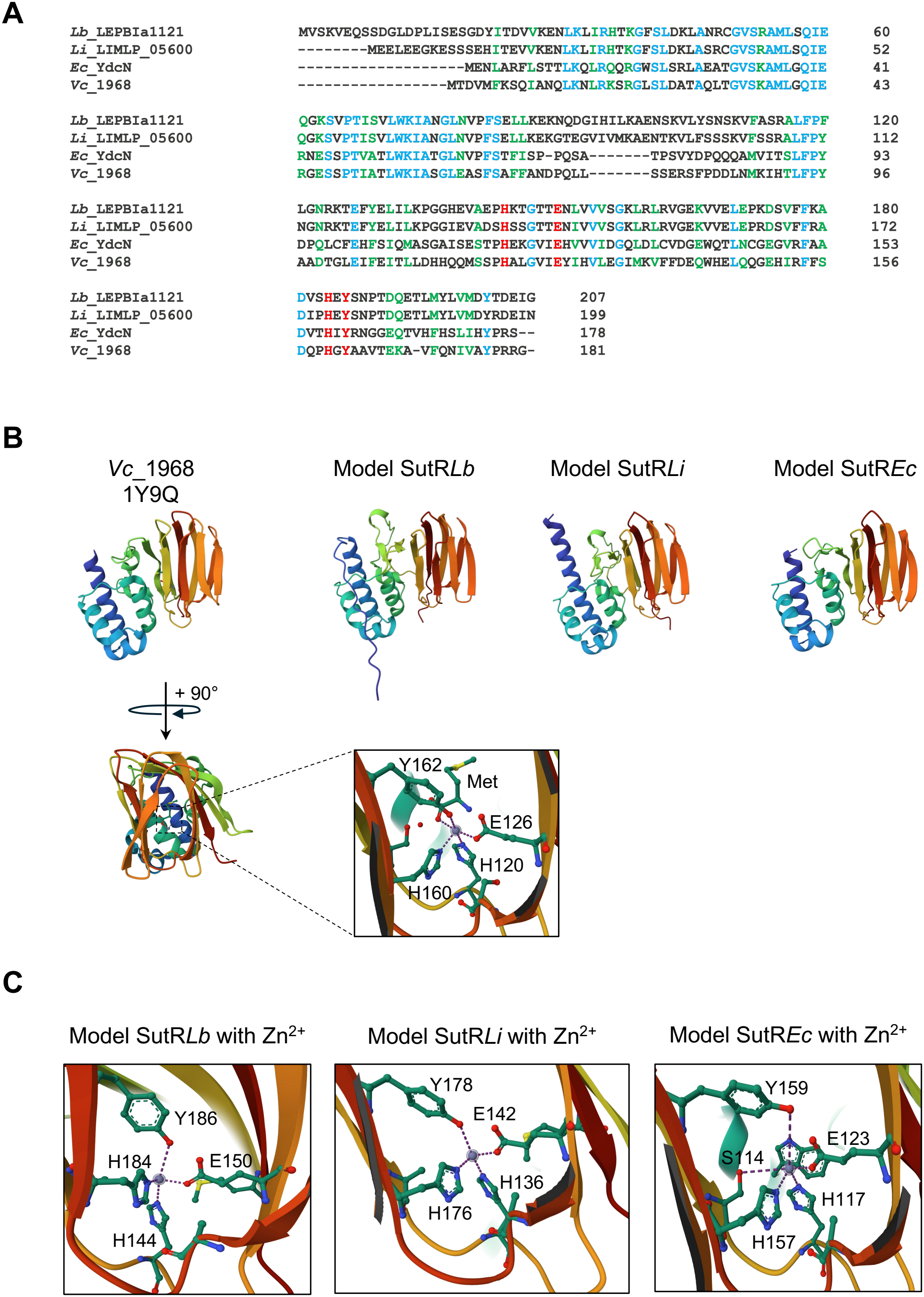
*In silico* analyses of SutR homologs. (A) Protein sequence alignment of SutR homologs in *L. biflexa* serovar Patoc strain Patoc1 Paris (LEPBIa1121, Uniprot: B0SN53), *L. interrogans* serovar Manilae strain L495 (LIMLP_05600, GenBank: AKP27694.1), *E. coli* K12 (YdcN, Uniprot: P77626), and *Vibrio cholerae* Vc_1968 ORF (Uniprot: 9KQN0). Identical or conserved residues are shown in blue and green, respectively. The residues in red are the residues involved in metal coordination in Vc_1968. (B) Crystal structure of the VC_1968 ORF (PDB: 1Y9Q) and predicted tertiary structures of SutR monomer homologs in *L. biflexa* (SutR*Lb*), *L. interrogans* (SutR*Li*), and in *E. coli* (SutR*Ec*). The structure of VC_1968 is depicted in two orientations with a close up of the Zn^2+^ coordination. Zinc is represented by a purple ball. The residues involved in metal coordination are labelled with their numbering in protein sequence. Met indicates a free methionine ligand. The predicted structures are without any metal. (C) Predicted Zn^2+^ ion (represented by a purple ball) coordination site of SutR monomer homologs in *L. biflexa* (SutR*Lb*), *L. interrogans* (SutR*Li*), and in *E. coli* (SutR*Ec*). The residues involved in metal coordination are labelled with their numbering in protein sequence.

The closest homolog of SutR*Lb* with a crystalized structure is the *Vibrio cholerae* ORF Vc_1968. This protein was crystalized with a Zn^2+^ ion and a free methionine ligand (pdb: 1Y9Q (24)). The metal binding site was located within the Cupin domain, and the metal was coordinated by 4 residues (His120, Glu126, His160 and Tyr162) and the free methionine. These four residues are conserved in SutR*Ec*, SutR*Lb* and SutR*Li* (Figure 6A) and 3D structure prediction in the presence of a metal also indicates a similar metal coordination architecture in the different SutR homologs (SutR*Ec*, SutR*Lb*, and SutR*Li*) involving the four aforementioned residues (SutR*Ec* His117, Glu123, His157, and Tyr159; SutR*Lb* His144, Glu150, His184, and Tyr186; SutR*Li* His136, Glu142, His176, and Tyr178) (Figure 6C). It is worth noting a fifth residue (Ser114) is predicted to participate in the metal coordination in SutR*Ec* (Figure 6C).

A dimeric assembly can be predicted for SutR*Ec*, SutR*Lb*, and SutR*Li* (with or without metal) although the confidence level is lower for SutR*Lb* and SutR*Li* than for SutR*Ec* (Figure S9).

### SutR is ancestral to the *Leptospira* genus

The SutR protein sequence from *L. biflexa* (LEPBIa1121) was used to search for any close homolog in the reference genomes of all 74 *Leptospira* species, as well as in their closest ancestors *Leptonema Illini* and *Turneriella parva*. A total of 585 homologous proteins were found, but a subset of 77 closer homologs forming a monophyletic group with LEPBIa1121 could be retrieved (Figure S10). By focusing on the closest homologs of SutR, phylogenetic analyses revealed that SutR is present in all *Leptospira* species, regardless of the clades, as well as in *T. parva*. The homolog in *L. perolatti* did not cluster with those of the other P2 species (Figure 7A). This is likely due to the presence of a N-terminal extension (Figure S11). Whether this extension has biological significance or arises from an annotation artifact remains unknown. Of note, a second close homolog with high percentage of similarity with LEPBIa1121 was identified in *L wolffi* (Figure 7A). Interestingly, multiple sequence alignments of the 74 *Leptospira* SutR orthologs exhibited a high conservation, with 127 amino acids being conserved in 100% of sequences (Figure S11). However, the genomic context of *sutR* varied considerably between phylogenetic clades (Figure 7B, Figure S12). In the S clade, *sutR* was consistently flanked by genes encoding ribosomal RNA or protein methyl transferases (*rsmI* and *prmA/C*), a synteny that was conserved across the entire clade except for *L. ryugenii* and *ilyithenensis* (Figure S12), whose neighborhoods appeared truncated likely due to contig boundaries. In contrast, greater syntenic diversity was observed in the P clade. In most species of the P2 clade, *sutR* was adjacent to genes coding for a pseudouridine synthase (*rluA*) and a gene of unknown function. The syntenic context of *sutR* was more variable across the P1 subclade, suggesting a more dynamic evolutionary history than in the S clade. Notably, in the P1 species *L. ellisii*, *sutR* exhibited a syntenic arrangement resembling that of the S clade, with flanking methyltransferase genes. In *L. santarosai*, *sutR* was located in the vicinity of several genes of the sulfate assimilatory pathway (Figure 7B, Figure S12). Altogether, these findings indicate that SutR was present in the Last Leptospiral Common Ancestor (LLCA) and vertically inherited in all *Leptospira* clades, albeit with clade-specific variation in its genomic neighborhood.

**Figure 7.**
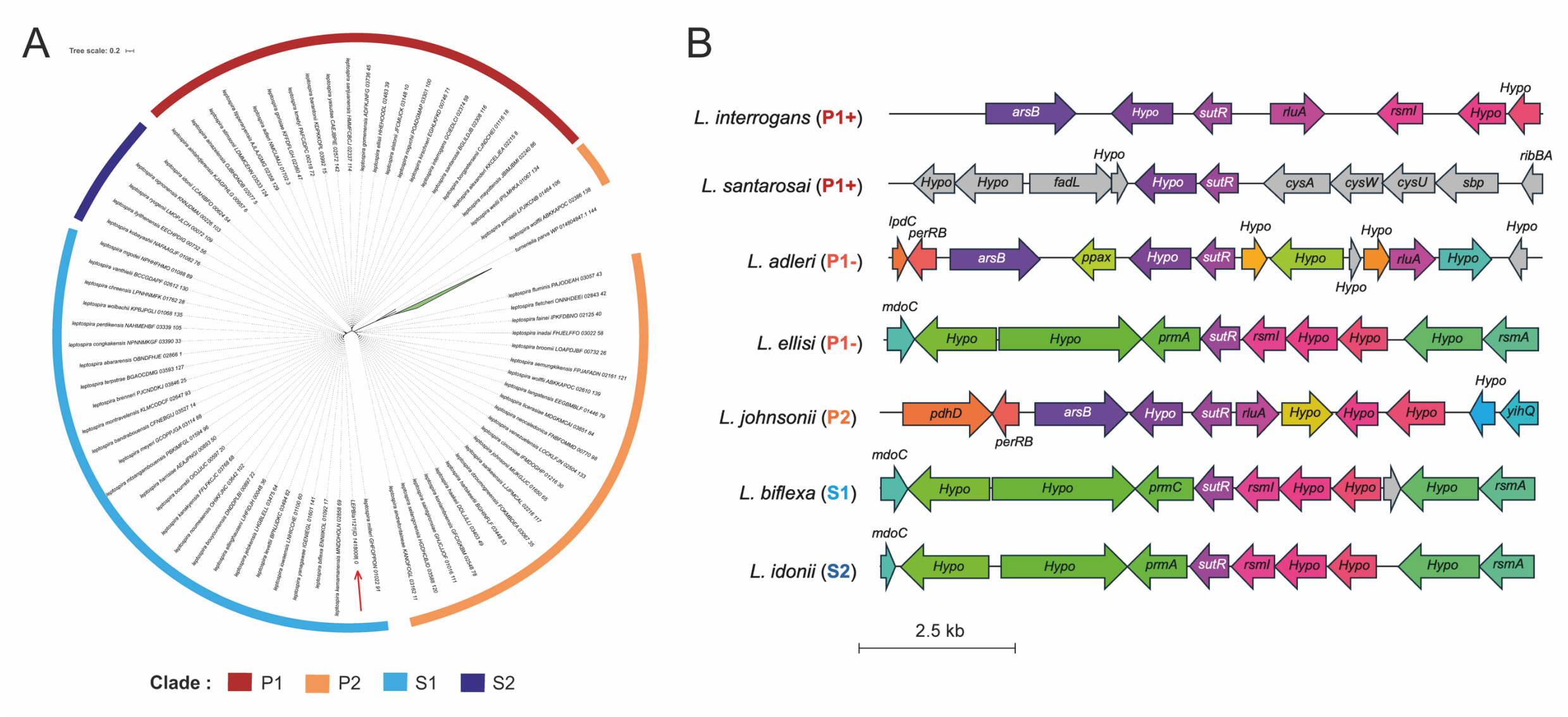
Phylogenetic analysis of SutR homologs in *Leptospira* genus. (A) Phylogenetic tree of the closest SutR*Lb* homologs in *Leptospira* spp. and *T. parva.* The tree was inferred from an alignment of all SutR*Lb* homologs identified in the 74 *Leptospira* species and the closely related spirochetes *Leptonema Illini* DSM 21528 and *Turneriella parava* DSM 21527, as described in the Materials and Methods section. To highlight the closest homologs to SutR*Lb*, the complete tree, shown in Figure S10, was cropped accordingly. Collapsed branches are indicated by the green triangle. *Leptospira* clades are labeled on the tree. The input sequence (LEPBIa1121) for the search is indicated by the red arrow. (B) Genomic organization of the *sutR* loci in representative *Leptospira* species. Homologous genes are depicted in identical colors across species to highlight conservation. The corresponding synteny analysis for the entire *Leptospira* genus is presented in Figure S12.

### SutR is a repressor of the sulfate assimilatory reduction pathway in *L. biflexa*

To determine the exact function and the regulon of SutR in *L. biflexa*, we deleted the *sutR* gene and compared the transcriptomes of the mutant and wild-type strains, in the absence or presence of 50 µM PQ. Inactivation of *sutR* led to the differential expression of 104 genes (with |Log2FC|>1 and padj<0.05) in the absence of PQ (Table S4, Figure S13A). Exposure of the Δ*sutR* mutant to PQ resulted in the differential expression of 251 genes, and when compared to the WT in the same condition (Δ*sutR* + PQ versus WT + PQ), 65 genes were differentially expressed (Table S4, Figure S13B-C).

In the Δ*sutR* mutant, most of the genes involved in the sulfate assimilatory pathway, including *sirA*, *cobA1*, *sbp*, *cysTWAHDNIJ* and *metWXY*, were among the most upregulated genes (Table S5, Figure 8A). Upregulation of this pathway was confirmed by RT-qPCR and complementation of the Δ*sutR* mutant restored a basal expression of these genes similarly to what observed in the WT strain (Figure 8B). This demonstrates that SutR represses most of the genes of the sulfate assimilatory pathway. These genes were not further upregulated in the Δ*sutR* mutant upon exposure to PQ compared to the wild-type strain with PQ (Table S5, Figure 8A), suggesting that in that condition, their upregulation is solely due to the alleviation of direct or indirect repression by SutR. Interestingly, *cysK2*, which is the only *cysK* homolog in *L. biflexa* that is upregulated with PQ, was not differentially expressed in the Δ*sutR* mutant, indicating the probable involvement of another regulator for this gene.

**Figure 8.**
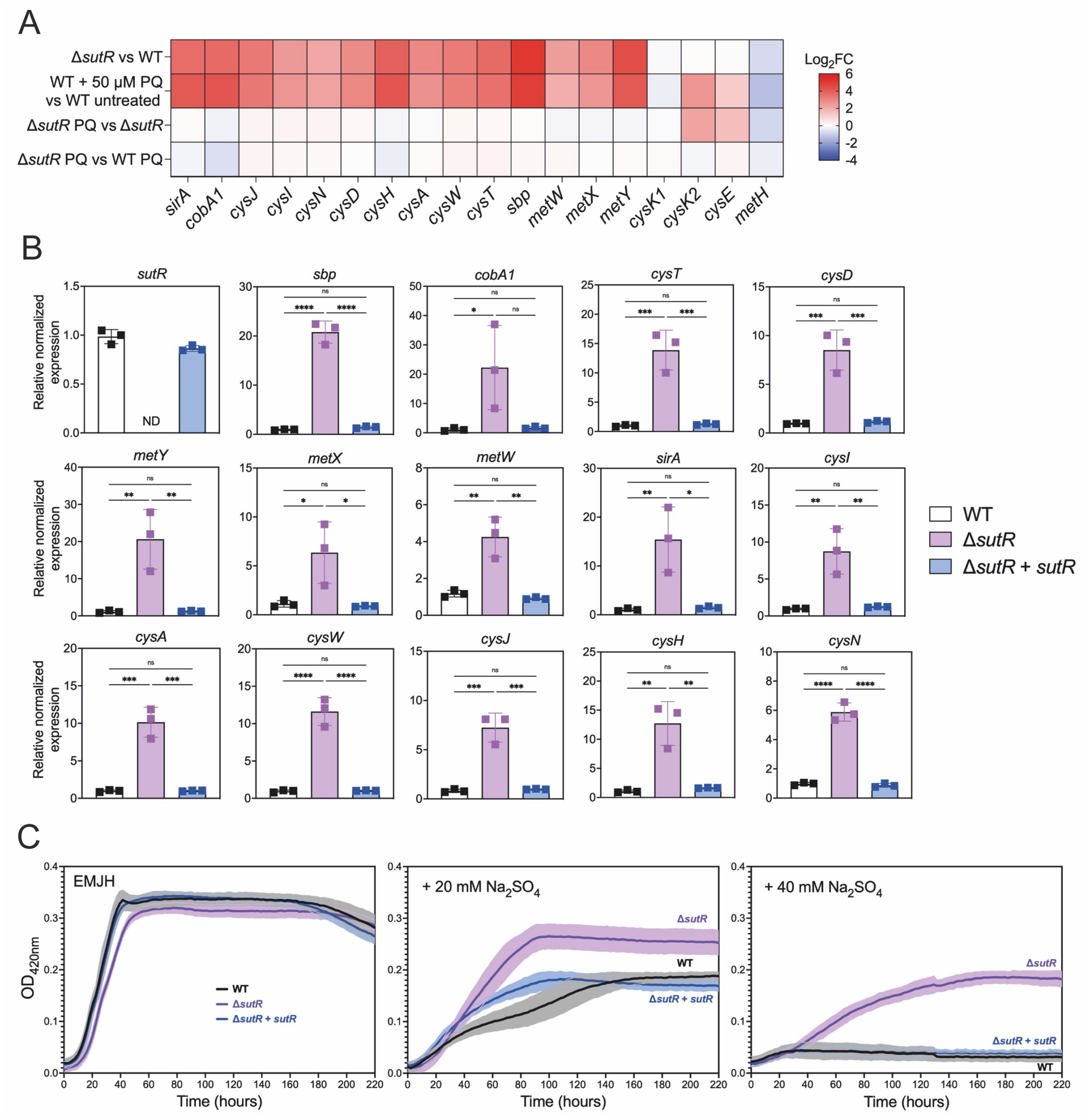
SutR controls the assimilatory sulfate reduction pathway in *Leptospira biflexa*. (A) Heat map of differential expression (expressed as Log_2_FC) of selected genes involved in assimilatory sulfate reduction, cysteine and methionine biosynthesis pathways in the Δ*sutR* mutant and wild-type strain with or without 50 µM PQ. The color gradient from blue to red indicates low to high Log_2_FC values. Log_2_FC and p-adjusted values are indicated in Table S4. (B) The expression of the indicated genes was measured by RT-qPCR in the WT, Δ*sutR* mutant, and complemented Δ*sutR* mutant (Δ*sutR* + *sutR*) strains. Data are means and SD of three independent experiments. Statistical analyses were done by an Ordinary One-Way Anova with Tukey’s multiple comparisons tests (*, p-value<0.05; **, p-value<0.01; ***, p-value<0.001; ****, p-value<0.0001; ns: non significant). ND: not detected. (C) Growth of the *L. biflexa* WT and the Δ*sutR* mutant carrying an empty pMaORI vector (WT and Δ*sutR*, respectively), as well as the complemented *sutR* mutant strain (Δ*sutR + sutR*) in EMJH without or with 20 mM and 40 mM sulfate in a 96-well plate. Data are means and SD from three independent experiments. SD is shown as filled area surrounding the curves.

Next, we tested whether SutR*Lb* represses its own expression as demonstrated for SutR*Ec* (23). While we could confirm the repression alleviation of *sbp* in the Δ*sutR* mutant using GFP transcriptional reporter fusion approach, the GFP fluorescence of *L. biflexa* expressing a P*sutR*::*gfp* transcriptional fusion was comparable whether or not *sutR* was inactivated (Figure S14). This result indicates that SutR*Lb* does not control its expression and does not belong to its own regulon.

To assess whether the constitutive upregulation of the assimilatory sulfate reduction pathway in the Δ*sutR* mutant led to a better ability to metabolize sulfate, we compared the growth of this mutant with that of *L. biflexa* WT strain in the presence of increasing sulfate concentration. When 20 or 40 mM Na_2_SO_4_ were added to the EMJH medium, the growth of the WT and complemented Δ*sutR* strains was more impaired than that of the Δ*sutR* mutant. This confirmed the role of SutR in regulating sulfate uptake and metabolism in *L. biflexa* (Figure 8C).

In the Δ*sutR* mutant, most of the DEGs (93 out of 104) were also differentially expressed in the WT strain upon exposure to PQ (Figure S13D), as observed for the genes of the assimilatory sulfate reduction pathway. For instance, the LEPBIb0057-0064 cluster, encoding a cbb3-type cytochrome C oxidase complex, was downregulated both upon exposure to ROS in the WT strain and upon *sutR* inactivation (Table S5), although the presence of PQ led to a further downregulation in the Δ*sutR* mutant. Also, genes coding for the factors of the nitrogen (and/or nitrate, nitrite, ammonium) uptake and metabolism (including *glnK*, *glnA*, *amtB2*, *narB*, *nark*, *nirB*, *nirD*, *cobA2*) were downregulated upon *sutR* inactivation (Table S5, Figure S13E). These genes were also downregulated in the WT strain upon exposure to PQ. On the contrary, they were significantly upregulated in the Δ*sutR* mutant in the presence of PQ.

Collectively, these findings demonstrate that, in *L. biflexa*, SutR is the transcriptional repressor of the assimilatory sulfate reduction pathway responsible for the increased expression of this pathway under oxidative stress. More widely, SutR appears to play a significant role in the control of its oxidative stress response.

### SutR participates in the adaptation to oxidative stress in *L. biflexa* and *E. coli*

Since SutR*Lb* represses the assimilatory sulfate reduction pathway leading to cysteine biosynthesis and since this pathway is upregulated upon exposure to ROS in *L. biflexa*, we tested whether the SutR regulator had any role in the adaptation to oxidative stress. The growth of the Δ*sutR* mutant was severely impaired in the presence of PQ and diamide, a thiol-specific oxidant, compared to the WT and Δ*sutR* complemented strains (Figure 9A). Consistent with these phenotypes, the ability to survive in the presence of PQ or diamide was lower in the Δ*sutR* mutant than in the WT and Δ*sutR* complemented strains (Figure 9B). However, inactivating *sutR* did not significantly affect the ability of *L. biflexa* to grow or survive in the presence of H_2_O_2_ (Figure 9). Thus, SutR is involved to some extent in the fitness of *L. biflexa* during oxidative stress.

**Figure 9.**
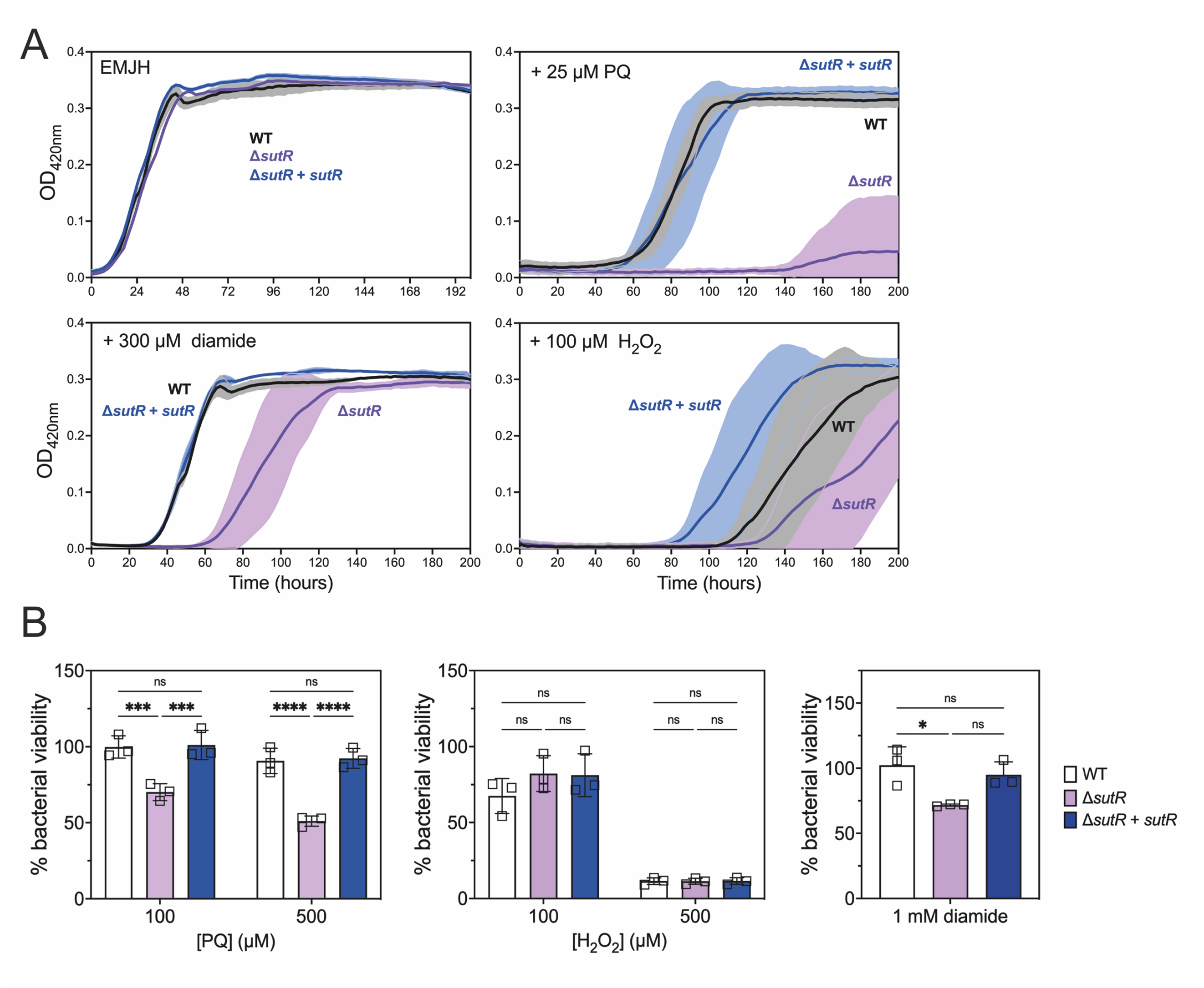
SutR participates in the adaptation to paraquat and diamide stress in *L. biflexa*. (A) Growth of the *L. biflexa* WT and the Δ*sutR* mutant carrying an empty pMaORI vector (WT and Δ*sutR*, respectively), as well as the complemented *sutR* mutant strain (Δ*sutR + sutR*) in EMJH (upper-left panel), with 25 µM PQ (upper-right panel), with 300 µM diamide (lower-left panel) or 100 µM H_2_O_2_ (lower-right panel) in a 96-well plate. Data are means and SD from three independent experiments. Standard deviation is shown as filled area surrounding the curves. (B) Survival of the *L. biflexa* WT and the Δ*sutR* mutant carrying an empty pMaORI vector, WT and Δ*sutR*, respectively), and the complemented *sutR* mutant strain (Δ*sutR + sutR*) after a one-hour exposure to PQ (left panel), H_2_O_2_ (middle panel) and diamide (right panel). The percent of viability was determined using the Alamar Blue^®^ assay. Data are means and SD from three biological replicates. Statistical analyses were done by Anova with Tukey’s multiple comparisons tests (*, p-value<0.05; ***, p-value<0.001; ****, p-value<0.0001; ns, non significant).

In order to assess whether this phenotype could be generalized to other bacterial species, we investigated the survival of a *sutR* mutant of *E. coli* in the presence of oxidants. The *E. coli* Δ*sutR* mutant exhibited a reduced survival in the presence of H_2_O_2_ compared to the WT and its complemented strains (Figure 10 and Figure S15A). However, no survival defect was observed upon exposure to PQ or diamide (Figure S16). It should be noted that inactivation of *sutR* both in *E. coli* and in *L. biflexa* resulted in a slight growth defect in the absence of any oxidants, although this defect was not complemented in *E. coli* (Figure 8C and Figure S15B). Still, the involvement of SutR in the adaptation to oxidative stress can be extended to the *E. coli* homolog. These findings demonstrate that SutR contributes to bacterial fitness in both *E. coli* and *L. biflexa* upon oxidative stress.

**Figure 10.**
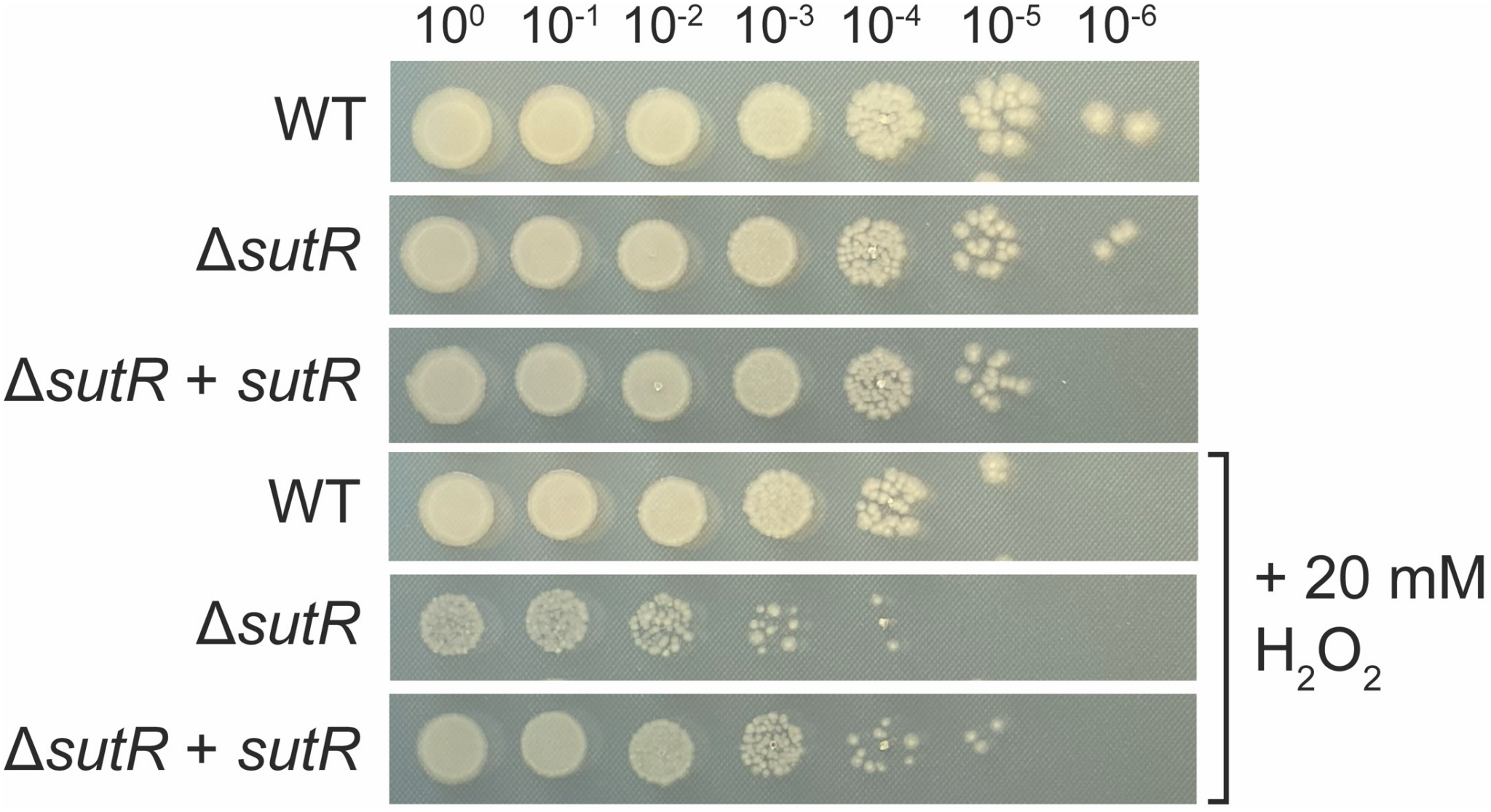
SutR participates in the adaptation to peroxide stress in *E. coli*. *E. coli* BW25113 carrying the empty pBAD24 (WT), *E. coli* JW1430-1 carrying the empty pBAD24 (Δ*sutR*) and *E. coli* JW1430-1 containing a pBAD24 bearing the *sutR* ORF (Δ*sutR* + *sutR*), were exposed to 20 mM H_2_O_2_ for 15 minutes and subsequently analyzed by spot assay. Serial dilutions are indicated at the top of the panel. The data are one replicate representative of three independent experiments.

## Discussion

Tolerance to ROS mainly relies on enzymatic activities that rapidly reduce and eliminate oxidants. Genome analyses had already pinpointed differences in the antioxidant enzyme-encoding gene repertoire across *Leptospira* species (3). Notably, species of the P1 clade encode a periplasmic catalase KatE not found in most species of the other clades (P2, S1 and S2) (3). We previously showed that *katE* is upregulated upon oxidative stress and required for the survival in the presence of H_2_O_2_ and virulence in *L. interrogans* (13, 14, 17). Another significant difference is the presence of additional antioxidant enzymes, i.e. SodB, KatG, AhpC2 and AhpF, in most of species of the S clade. Here, we show that genes encoding these antioxidant enzymes participate in the transcriptional response of *L. biflexa* to both ^•^O_2_^-^ and H_2_O_2_. Interestingly, we demonstrate a role for KatG in growth in the presence of H_2_O_2_ whereas AhpC2 contributes more to tolerance to ^•^O_2_^-^. This strongly suggests that while the catalase KatG reduces exogenous H_2_O_2_, the peroxidase system AhpC2F participates preferentially in the reduction of endogenous H_2_O_2_ produced upon the SodB-catalyzed dismutation of ^•^O_2_^-^. The difference in the phenotype of the Δ*katG* and Δ*ahpC2* mutants could also result from the kinetic properties of the respective enzymes. As proposed by Mishra & Imlay (5), catalases could have an optimal enzymatic activity for H_2_O_2_ concentration in the millimolar range while AhpC peroxidases could be more active at lower H_2_O_2_ concentration (in the low-micromolar range), as it is the case in the presence of ^•^O_2_^-^. In addition, compensation by other peroxidases (e.g. AhpC1 and CCPA) could mask the roles of KatG and AhpC2 in the elimination of H_2_O_2_.

Despite numerous attempts, inactivation of *sodB* and *ahpC1* could not be achieved, precluding us from investigating the role of these gene-encoded enzymes in the adaptation of *L. biflexa* to oxidative stress. A superoxide dismutase activity could be measured when *L. biflexa* SodB is produced in *L. interrogans*, an organism naturally deficient in SOD (18), indicating that *sodB* encodes an active SOD. Inactivation of *ahpC1* in *L. interrogans* led to a reduced fitness in the presence of ^•^O_2_^-^ (14). This suggests a role for AhpC1 in the reduction of low H_2_O_2_ concentrations produced endogenously upon ^•^O_2_^-^ dismutation similarly to the role of AhpC2 in *L. biflexa* suggested by the present study. The upregulation of *ahpC1* upon oxidative stress in *L. biflexa* suggests a similar role in saprophytes.

The *ccpA* gene encoding a cytochrome C peroxidase was not differentially expressed upon oxidative stress in *L. biflexa*, in contrast to what was observed in *L. interrogans* (14, 18). In this study, we show that this difference in *ccpA* induction between the two species could be easily explained by a difference in their constitutive expression. Indeed, *ccpA* is among the most highly expressed genes in the absence of any ROS in *L. biflexa* whereas it ranks among the 50% least expressed genes in *L. interrogans* (14, 18). In the pathogenic model, *ccpA* is repressed by PerRA and its ROS-triggered upregulation is due to a derepression when oxidized PerRA dissociates from its promoter. There is a PerRA ortholog in *L. biflexa* (3) but whether *ccpA* is also under the control of PerRA in saprophytes remains to be demonstrated. Regardless, our study indicates that *L. biflexa* has evolved to maintain high constitutive *ccpA* expression. As in many other bacteria, leptospiral CCPA is predicted to be localized in the periplasm. Its constitutive high expression in *L. biflexa* could be explained by the absence of a periplasmic catalase in this species. In fact, *katE* is constitutively highly expressed in *L. interrogans* due to poor repression by PerRA (17). Therefore, a high constitutive catalase activity in the periplasm of *L. interrogans* could have driven the repression of *ccpA* in this species. In contrast, the absence of any catalase activity in the periplasm of *L. biflexa* could have been at the origin of a constitutive expression of *ccpA*. Obtaining a *ccpA* mutant in *L. biflexa* will be essential to demonstrate a role of this gene in the tolerance to ROS.

These findings can be summarized in a model of adaptation to oxidative stress in both pathogenic and saprophytic models (Figure 11). These species encode different ROS-scavenging enzymes and express differently their orthologous antioxidant enzymatic activities according to their respective ecological niches. The highly virulent species of the P1 clade, such as *L. interrogans*, are equipped with two periplasmic H_2_O_2_-scavenging enzymes, i.e. a constitutively highly expressed catalase KatE and a ROS-induced CCPA. This arsenal allows them to cope with high concentrations of external H_2_O_2_ as encountered within a host during infection. Consistent with this model is the requirement of the catalase KatE for the virulence of pathogenic *Leptospira* (13, 17) and the higher tolerance of *L. interrogans* to H_2_O_2_ compared to *L. biflexa* as demonstrated here and in a previous study (13). In contrast, the saprophytic model *L. biflexa* compensates for the absence of a periplasmic catalase by a high constitutive expression of a periplasmic CCPA. This is coherent with an environment with low to moderate external H_2_O_2_ concentrations. Moreover, *L. biflexa*, which encodes a SOD, is very likely exposed to higher cytoplasmic H_2_O_2_ concentrations endogenously produced through the ^•^O_2_^-^ dismutation. Consistent with this is the presence of additional catalase and peroxidase enzymes (KatG and AhpC2F) in *L. biflexa*, predicted to be localized in the cytoplasm, with a role in the adaptation to oxidative stress as demonstrated here. Accordingly, we could show here that *L. biflexa* exhibited a greater tolerance to the superoxide-producing compound paraquat than *L. interrogans*.

**Figure 11.**
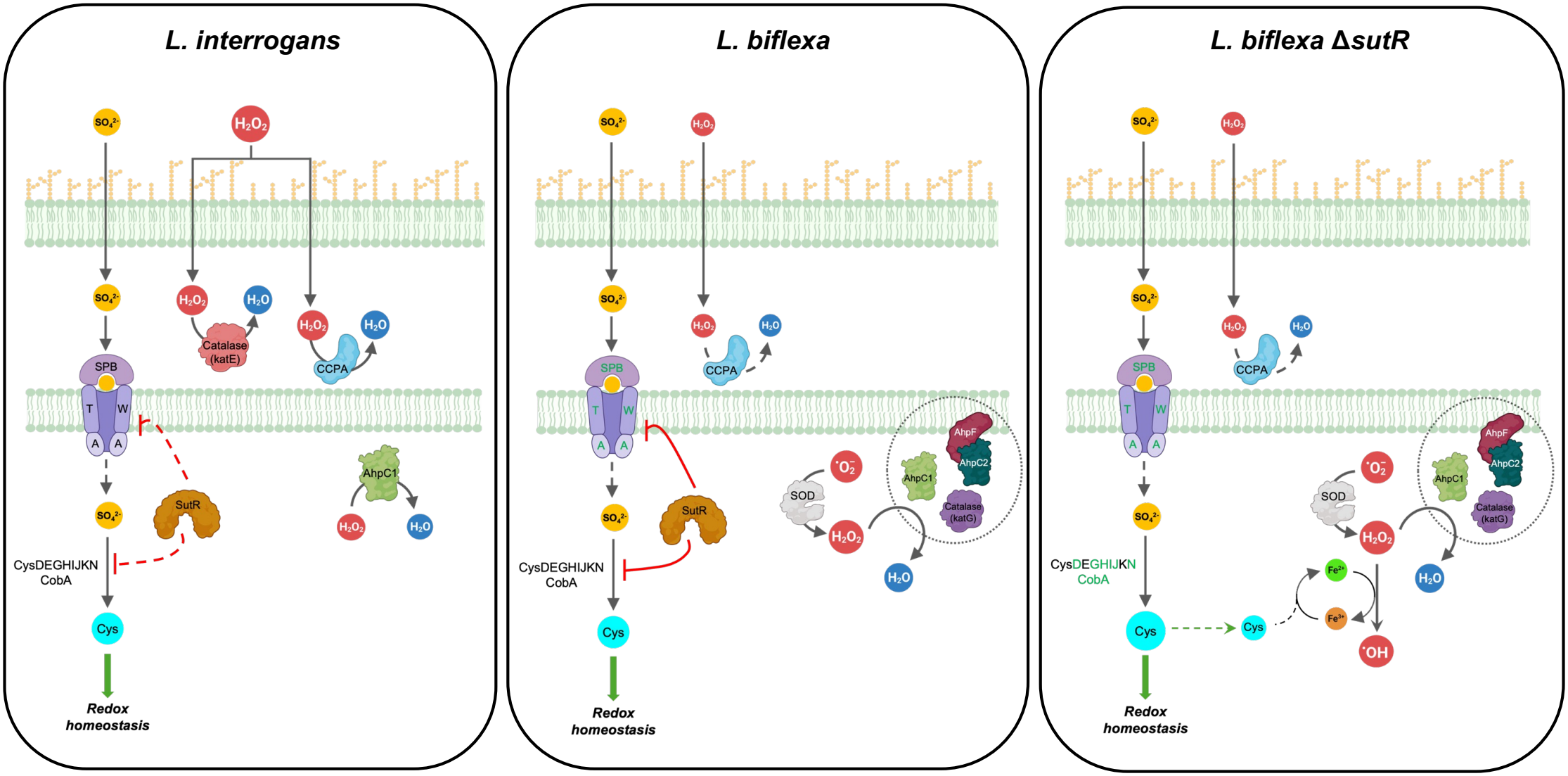
Model for the mechanism of adaptation to oxidative stress in *L. biflexa*. Major ROS-scavenging enzymes induced upon exposure to oxidants in *L. biflexa* are depicted (middle panel) with their putative cellular localization and their respective role in the adaptation to oxidative stress. The sulfate assimilatory reduction pathway, upregulated upon exposure to ROS, is also represented from sulfate uptake to cysteine biosynthesis. Similar mechanisms are also represented in *L. interrogans* (left panel) and in the *L. biflexa* Δ*sutR* (right panel) where the absence of SutR could lead to the accumulation of cysteine and a higher reduction of reduced iron, fueling the Fenton reaction. The size of the ROS and cysteine forms indicates their amount. Dashed arrows and lines are reactions not yet demonstrated in *Leptospira*. Genes repressed by SutR are in green.

We also show that genes of metal homeostasis and respiration were differentially expressed concomitantly to the deregulation of ROS-scavenging enzymes. The upregulation of many genes of iron/heme uptake was unexpected and rather counterintuitive as downregulation of iron import and upregulation of iron sequestration would be expected to prevent accumulation of free iron and subsequent hydroxyl radical production by the Fenton reaction. In fact, the orthologous genes in the pathogenic species *L. interrogans* were unchanged or downregulated in the same condition (Figure 3). Interestingly, a similar pattern, i.e. upregulation of iron/heme uptake genes, was also observed in *L. biflexa* exposed to the iron chelator DIP (Figure 3) (22). This suggests that upon oxidative stress, *L. biflexa* senses an iron/heme deficiency and induces pathways for iron/heme availability. This could be necessary for the activity of the multiple iron– and heme-dependent antioxidant enzymes, or mononuclear enzymes and iron-sulfur cluster-containing proteins that are potentially damaged during oxidative stress.

In addition, genes encoding a cbb3-type complex IV (*cco* genes) and denitrification genes (*nor* genes) were markedly down-regulated in the presence of ROS. Interestingly, these two complexes are absent in *L. interrogans*, and further investigations will be required to elucidate their role in the adaptation to oxidative stress in *L. biflexa*. Overall, the deregulation of respiration pathways, alongside that of iron/heme homeostasis, may reflect a downstream consequence of ROS accumulation rather than direct defense mechanisms against oxidative stress.

A key finding of our study is the demonstration that the sulfate assimilatory reduction pathway is a conserved ROS-induced and SutR-controlled pathway in *Leptospira*. Indeed, we identified SutR as the main repressor of this pathway and showed that ROS-dependent induction of this pathway was solely due to a derepression by SutR. This regulator was first characterized in *E. coli* (YdcN) as the repressor of some genes related to sulfur-containing amino acid biosynthesis, including *cysE* (coding for a serine acetyl transferase) and *yjcS* (encoding a sulfatase), and genes encoding a protein containing an iron-sulfur cluster (such as *thiI*, a gene involved in thiazole synthesis) (23). Therefore, YdcN was named SutR for sulfur utilization regulator, even though its relationship with the sulfate assimilatory reduction pathway was not clearly established. This pathway is generally controlled by either the activator CysB (in *E. coli* or *P. aeruginosa*) or the repressor CymR (in *B. subtilis* (25) or *Staphylococcus aureus* (26)). CysB, CymR and their regulons are generally upregulated upon oxidative stress in several bacteria (27–31). Depending on the conditions, an *E. coli cysB* mutant either did not exhibit any change in (30) or exhibited a higher survival in the presence of H_2_O_2_ (32). Likewise, *cysB* inactivation led to an increased catalase activity and tolerance to ROS in *Salmonella typhimurium* (29), suggesting that cysteine auxotrophy in the *cysB* mutant triggered a better tolerance to oxidative stress. In *B. subtilis* and *S. aureus*, *cymR* mutants exhibited an increased sensitivity to ROS, very likely due to the accumulation of toxic levels of sulfide, cystine and cysteine (33, 34).

*Leptospira* spp. encode neither CysB nor CymR and, as demonstrated here, in such a genetic background, SutR is the main, if not the only, regulator of the *cys* genes. Our findings indicate that leptospiral SutR recapitulates several features of CysB and/or CymR regulators, i.e. its expression and that of its regulon are increased upon oxidative stress and its inactivation leads to a higher sensitivity to oxidants. Therefore, we show that SutR is the functional homolog of CysB and CymR in the absence of these regulators. Interestingly, a reduced tolerance to ROS is also observed for the *sutR* mutant in *E. coli* as shown here. One hypothesis would be that SutR controls the expression (directly or indirectly) of an unknown factor involved in tolerance to oxidants. Alternatively, by controlling the sulfate assimilatory reduction pathway, SutR might fine-tune the intracellular cysteine content to maintain an optimal level well-suited for the redox homeostasis. As proposed previously (32), the accumulation of intracellular cysteine when the sulfate assimilatory reduction pathway is highly derepressed (as in the *sutR* mutant) might favor reducing ferric into ferrous iron, fueling thereby the Fenton reaction and hydroxyl radical production, and increasing the sensitivity to ROS (Figure 11). By showing the relationship between the sulfate assimilatory reduction pathway and adaptation to oxidative stress, the present study highlights the importance of tightly regulating the metabolism of sulfur-containing amino acids by SutR. Importantly, the fact that a similar role of SutR could be extended to unrelated bacterial species such as *E. coli* suggests that this function is broadly conserved.

In conclusion, our study uncovers the role of key antioxidant enzymes in *Leptospira* saprophytes and reveals clade-specific strategies for ROS defense within the genus. We further identify SutR as the master regulator of the sulfate assimilatory reduction pathway and show that regulation of this pathway by SutR might be critical to maintaining defenses against oxidants. Future investigation examining SutR function across diverse bacterial lineages will determine whether SutR-regulated sulfur metabolism represents a broadly conserved mechanisms linking sulfur-containing amino acid homeostasis and redox defense.

## Materials and Methods

### Strains and plasmids

The strains used in this study are listed in Table S6. *Leptospira* strains were grown aerobically in Ellinghausen-McCullough-Johnson-Harris (EMJH) medium at 30°C, with shaking at 100 rpm. *E. coli* stains were cultivated in Luria-Bertani (LB) medium at 37°C, with shaking at 200 rpm. *E. coli* π1 and β2163 strains were cultivated in LB medium supplemented with 0.3 mM thymidine or diaminopimelic acid, respectively. When needed, kanamycin or spectinomycin were added in the medium at 50 µg/mL, and ampicillin was added at 100 µg/mL. When required, L-arabinose was also added in the medium at 0.2%.

### Gene deletion

Generation of Δ*sutR*, Δ*katG* and Δ*ahpC2* mutant strains in *L. biflexa* str. Patoc1 was performed by allelic exchange as described previously (35). Briefly, leptospires were electroporated with suicide vectors (pMK_sutR_kanR, pMK_katG_kanR and pMK_ahpC2_kanR, see Table S7) bearing a kanamycin resistance cassette flanked by two 1kb regions homologous to the flanking regions of the target gene (Geneart synthesis, Life technologies). Transformants were plated on selective solid EMJH agar supplemented with kanamycin. Selected clones were screened by PCR using primers (Table S8) that allowed to differentiate double recombinants (*i.e.* deletion mutants) from single recombinants. The replacement of the complete open reading frame with the resistance cassette was verified by sequencing the amplified locus using Sanger technology (Eurofins).

### RNA purification

To determine the transcriptomic response of wild type *L. biflexa* str. Patoc1 to ROS, four biological replicates of exponentially growing bacteria (OD_420_≈0.2, 2.5 x 10^8^/mL) were exposed to several ROS concentrations at 30°C. Hydrogen peroxide (Sigma) exposures were 1 µM for 15 min, 5 µM for 30min, 10 µM for 30 min and 50 µM for 30 min. Exposures to superoxide-generating compound paraquat (1,1′-Dimethyl-4,4′-bipyridinium dichloride, Sigma) (PQ) were performed with 25 µM for 30 min and 50 µM for 1h. Different untreated samples were used as controls for the exposure to H_2_O_2_ and PQ. For the analysis of the Δ*sutR* mutant strain, three biological replicates of *L. biflexa* str. Patoc1 WT and Δ*sutR* strains were grown until OD_420_≈0.2, then exposed or not to 50 µM PQ during 1h at 30°C. After exposures to ROS, bacteria were harvested, resuspended in TRIzol lysis reagent (Thermo-Fisher Scientific) and stored at –80°C. Nucleic acids were extracted using the chloroform-isopropanol method applied to *Leptospira* as previously described (36). DNA was removed by DNAse treatment with the RNAse-free Turbo DNA-free turbo kit (ThermoFisher Scientific), following manufacturer’s recommendations. RNA integrity (RIN > 7.5) was verified using the Agilent Bioanalyzer RNA NanoChips (Agilent Technologies, Wilmington, DE).

For RT-qPCR experiments, total RNAs were extracted from TRIzol-lysed bacterial samples using the RNeasy Minit Kit (Qiagen). DNAse treatment was then performed using RNAse-free Turbo DNA-free kit (ThermoFisher Scientific).

### RNA sequencing

Libraries were built using the Illumina Stranded Total RNA Prep with Ribo-Zero library kit (Illumina, USA), adding custom primer design on rRNA following the supplier’s recommendations. Quality control was performed on an Agilent BioAnalyzer. Sequencing was performed on Illumina’s platforms NextSeq2000 to obtain 100 base single-end reads. The RNA-seq analysis was performed with Sequana 0.16.11 (37). We used the RNA-seq pipeline 0.19.1 (https://github.com/sequana/sequana_rnaseq) built on top of Snakemake 7.32.4 (38). Briefly, reads were trimmed from potential adapters using Fastp 0.23.2 (39), then mapped to the *L. biflexa* serovar Patoc strain Patoc1 Paris assembly (40) using Bowtie 2.4.5 (41). FeatureCounts 2.0.1 (42) was used to produce the count matrix, assigning reads to features using the corresponding genome annotation with strand-specificity information. Quality control statistics were summarized using MultiQC 1.17. Statistical analysis on the count matrix was performed to identify differentially regulated genes. Clustering of transcriptomic profiles were assessed using a Principal Component Analysis (PCA). Differential expression testing was conducted using DESeq2 library 1.34.0 (43) indicating the significance (Benjamini-Hochberg adjusted p-values, false discovery rate FDR < 0.05) and the effect size (fold-change) for each comparison. Differential expressions were expressed as logarithm to base 2 of fold change (Log_2_FC).

The circular heatmap visualization was obtained with the circlize package on RStudio v2024.04.2+764 (44). Gene functions were manually attributed according to their annotations from the MaGe interface on MicroScope platform (<u>mage.genoscope.cns.fr</u>) (45).

### Rank of gene expression

RNAseq data from *L. biflexa* serovar Patoc str. Patoc1 obtained in this study and from *L. interrogans* serovar Manilae str. L495 obtained previously (14, 18), exposed or not to either 50 µM PQ and 10 µM H_2_O_2_, were retrieved for analysis. For each of the 4 biological replicates, genes were ranked from the most (having the highest normalized counts) to the least expressed (having the lowest normalized counts), then the mean and SD of these ranks were calculated.

### Orthology inference and transcriptomic comparisons between *L. biflexa* and *L. interrogans*

To determine the orthologous genes between *L. biflexa* serovar Patoc str. Patoc1 and *L. interrogans* serovar Manilae str. L495, their proteome was retrieved from MicroScope platform (mage.genoscope.cns.fr) (45). Orthologies between the two proteomes were then inferred using OMA (Orthologous Matrix) standalone pipeline version 2.5.0 (46). The list of found orthologous pairs was combined with the transcriptomic data of the two strains when exposed to 50 µM PQ (this study and (18)). Orthologous genes were plotted according to their changes in expression (Log_2_FC) in both species using R version 4.4.0 and Rstudio version 2024.04.2+764. A schematic pipeline for this analysis is provided in Figure S7.

### Quantitative reverse transcription PCR (RT-qPCR)

Reverse transcription (RT) of purified RNAs was performed using the iScript cDNA synthesis kit (Bio-Rad), following manufacturer’s instruction. cDNA amplification was measured by real-time qPCR using the Ssofast Evagreen Supermix (Bio-Rad) and primers listed in Table S8. Reactions were performed with the CFX96 real-time PCR detection system (Bio-Rad). The relative gene expression levels were determined according to the 2^-ΔΔct^ method and using *flaB4* (LEPBIa1872) as reference gene.

### Complementation of the *L. biflexa* Δ*sutR* mutant strain

The Δ*sutR* mutant complementation was performed by expressing the *sutR* ORF in the pMaORI replicative vector (47). The *sutR* ORF together with its native promoter region (200 bp upstream region) were amplified from genomic DNA of *L. biflexa* Patoc str. Patoc1 using the *sutR* forward and reverse primers (Table S8). Then, the amplicon was cloned between the NotI and XbaI restriction sites in the pMaORI plasmid. The resulting vector (named pKC14) was amplified in *E. coli* π1 and sequenced in-full by Plasmidsaurus using Oxford Nanopore Technologies with custom analysis and annotation. The pKC14 plasmid was introduced in the Δ*sutR* mutant using *E. coli* β2163 conjugating strain as described elsewhere (48). Conjugants were selected on EMJH solid medium supplemented with spectinomycin, and resistant colonies were inoculated in liquid EMJH containing spectinomycin. The presence of pKC14 in the Δ*sutR* mutant strain was verified by PCR and *sutR* expression in the complemented strain was assessed by RT-qPCR (see Figure 8B).

### Complementation of the *E. coli* JW1430-1 strain

Complementation of the *sutR* mutant strain (JW1430-1) in *E. coli* was performed as follows. A pBad/His vector containing the *sutR* (*ydcN*) ORF was synthesized by Geneart synthesis (Life technologies) with codon optimization for *E. coli* (pBad/His_*sutR*, Table S7). The *sutR* ORF was amplified from the pBad/His_*sutR* plasmid using the *sutR_pBAD* primers (Table S8) and cloned between XbaI and HindIII sites in the pBAD24 vector (Table S7). The resulting vector, named pKC23, was sequenced in-full by Plasmidsaurus using Oxford Nanopore Technologies with custom analysis and annotation. Chemically competent *E. coli* BW25113 and JW1430-1 were transformed with either pKC23 or the empty pBAD24 vectors and selected on solid LB medium with ampicillin. The presence of pKC23 in the AmpR-resistant colonies was verified by PCR.

### *In silico* analyses of SutR homologs

The *Vibrio cholerae* Vc_1968 protein was identified as the structural of SutR of *L. biflexa* (SutR*Lb*) using Phyre 2.2 (49) and the Protein Data Bank (24) Multiple sequence alignments of SutR from *E. coli* (YdcN/SutR*Ec*), *L. biflexa* (SutR*Lb*), *L. interrogans* (SutR*Li*) and Vc_1968 was performed using ClustalW version 2.1. Their 3D structure modelling was achieved using the Alphafold server (https://alphafoldserver.com/) (50). Search for SutR orthologs in *Leptospira* species was performed as follows. The SutR*Lb* protein sequence was used as a query for a BLAST v2.13.0 search (51) against the reference proteomes of the 74 validated *Leptospira* species as well as of *Leptonema Illini* DSM 21528 and *Turneriella parava* DSM 21527 (Table S9) (6–9). Hits with an e-value ≤0.01 were kept and aligned by MAFFT v7.467 (L-INS-I algorithm) (52). This alignment was used to compute an HHM profile to search for missing hits in the same database with HMMer v3.3.1 (53). Significant hits with an e-value ≤0.01 were retained and aligned with MAFFT v7.467 (L-INS-I algorithm), then tree inference was performed with IQ-TREE v2.4.0 using the best-fit model (LG+F+G4) (54). The generated tree was visualized and annotated using interactive Tree Of Life (iTOL) v7.6 (55).

### Synteny analysis

The amino acid sequence of SutR from *Escherichia coli* K-12 (UniProt P77626) was used as the query for homologue identification. For each genome, the SutR query was searched against the corresponding genome nucleotide sequence using tblastn v2.12.0 (56) with an E-value threshold of 1e-5, retaining only the single best-scoring hit per genome. The genomic coordinates of each identified hit were used to extract a 10 kb flanking region (5 kb upstream and 5 kb downstream of the hit) using BEDTools v2.30.0 slop and getfasta functions (57). Each extracted genomic neighbourhood sequence was then independently re-annotated using Prokka v1.14.5 (58) with the --centre and –-compliant flags to generate valid GenBank output. Synteny relationships across all neighborhoods were visualized using clinker v0.0.28 (59), which performs pairwise protein sequence alignments between adjacent genomic loci and groups homologous genes by sequence similarity. The resulting interactive visualization maintained a consistent gene orientation and ordering across genomes, with genomes arranged according to the phylogenetic clade structure of the *Leptospira* genus.

### Determination of bacterial viability upon ROS exposure

Leptospiral viability was determined by exposing exponentially growing bacteria (OD_420_≈0.2) to given concentrations of oxidants in a 96-well plate for 1 hour at 30°C. The survival was then assessed using the Alamar Blue^®^ assay (Life Technologies) as described previously (60) by adding 20 µL of resazurin in a final volume of 200 µL. The plate was incubated at 30°C for 24 hours and the absorbance was measured at 570 and 600 nm. Viability was assessed by the reduction of blue resazurin into pink resorufin. The percentage of cell viability was calculated as the ratio of resazurin reduction for bacteria incubated with ROS to bacteria incubated without ROS.

To determine survival of *E. coli,* exponentially growing cultures (OD_600_≈0.45-0.5) in LB supplemented with ampicillin and L-arabinose 0.2% were normalized at OD_600_=0.4 and incubated for 15 minutes with H_2_O_2_. After the incubation, bacterial suspensions were diluted in tenfold serial steps up to the 10^−6^, and 5 μL of each dilution was spotted on LB agar medium. Plates were incubated overnight at 37°C.

### Growth measurements

For growth of *L. biflexa* WT and mutant strains, exponentially growing bacteria were inoculated at an initial OD_420_=0.01 in EMJH medium in a 96-well plate, with or without addition of oxidants. The growth was followed at 30°C by measurement of the OD_420_ every two hours in a TECAN Infinite® M Nano microplate reader with a few seconds of agitation just before the absorbance reading.

To compare the growth of *L. interrogans* and *L. biflexa,* exponentially growing bacteria were inoculated at 10^6^ bacterial/mL in EMJH flasks with or without ROS. Every day, bacteria were enumerated using a Petroff-Hausser Counting Chamber.

### Statistical analyses

Unless stated otherwise, all data are shown as means ± standard deviation (SD) of at least three independent biological replicates. Statistical analyses were performed with GraphPad Prism Software Version 10.2.1 or R Version 4.4.0. The details about statistical tests are provided in the corresponding figures or sections.

## Acknowledgments

This work is supported by a PTR (Programmes Transversaux de Recherche) grant (PTR1799-2024 EvoLeptOxy) from Institut Pasteur (Paris, France), and by National Institutes of Health grant P01 AI 168148. KC has received a PhD scholarship from BioSPC doctoral school (ED562, Université Paris Cité). FJV received a Senior research scholar salary award from the Fonds de Recherche du Québec – Santé. Authors are thankful to Georges Haustant, Elodie Turc and Laure Lemée from the Biomics Platform, C2RT, Institut Pasteur, Paris, France, supported by France Génomique (ANR-10-INBS-09) and IBISA, for the RNA sequencing experiments. We are also grateful to Jean-Marc Ghigo and Stanislas Thiriet Rupert, for providing the BW25113 and the JW1430-1 strains from the Keio collection, and to Pedro Dorado Morales for the gift of the pBAD24. We thank Ralèb Taher and Alexandre Giraud-Gatineau for critically reading the manuscript and valuable suggestions.

