## Supplementary information and figures for "SutR is a ROS-responsive repressor of the sulfate assimilatory pathway in *Leptospira*"

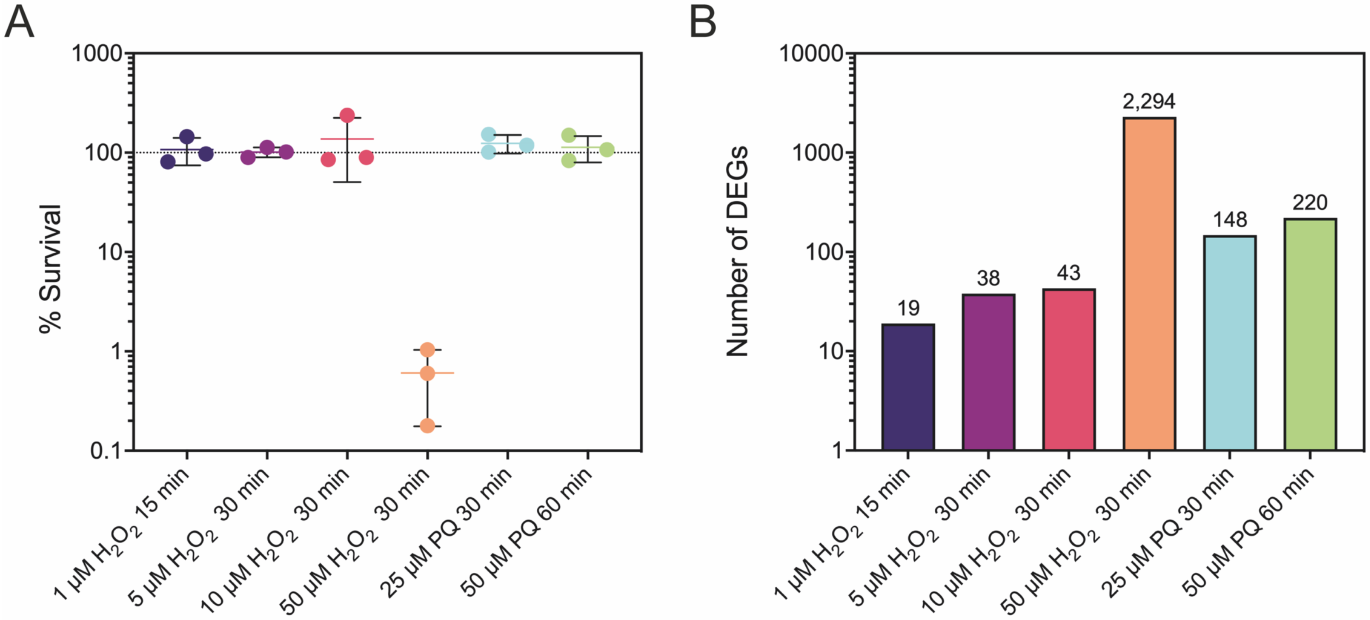

A
% Survival
1000
100
10
1
0.1
1 µM $H_2O_2$ 15 min
5 µM $H_2O_2$ 30 min
10 µM $H_2O_2$ 30 min
50 µM $H_2O_2$ 30 min
25 µM PQ 30 min
50 µM PQ 60 min
B
Number of DEGs
10000
1000
100
10
1
19
38
43
2,294
148
220
1 µM $H_2O_2$ 15 min
5 µM $H_2O_2$ 30 min
10 µM $H_2O_2$ 30 min
50 µM $H_2O_2$ 30 min
25 µM PQ 30 min
50 µM PQ 60 min


**Figure S1**

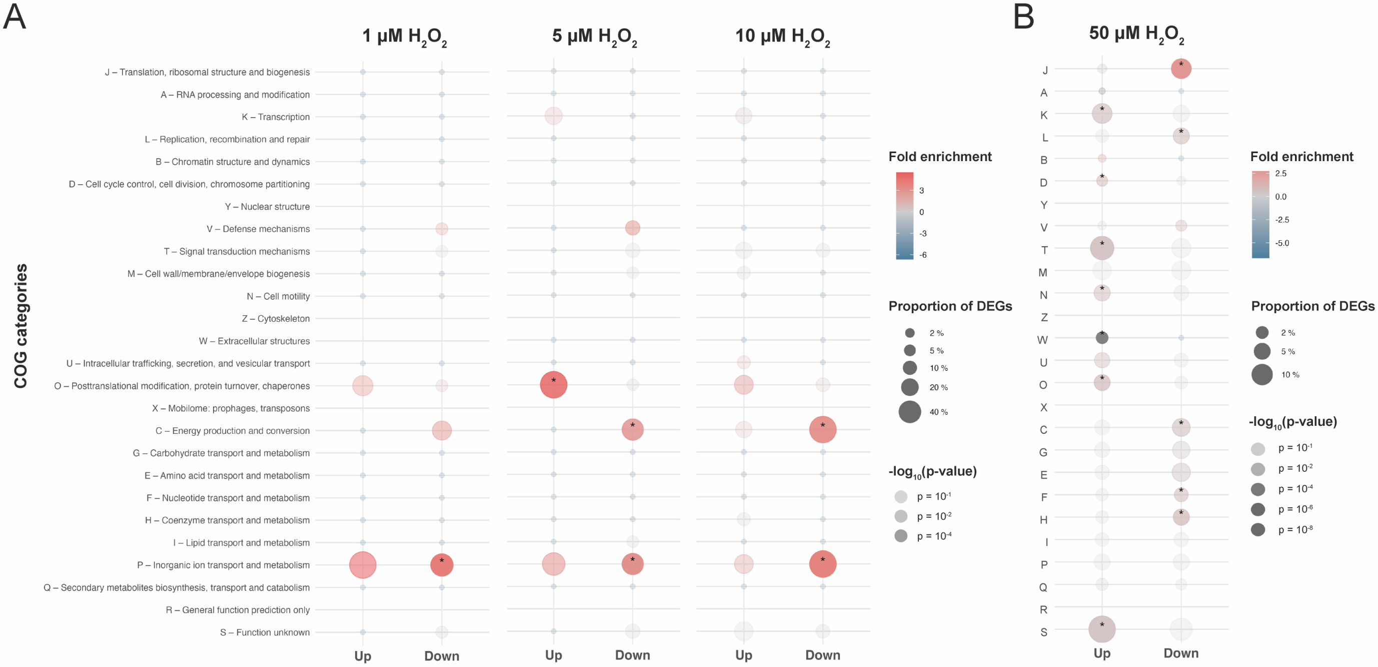

A
1 μM $H_2O_2$
5 μM $H_2O_2$
10 μM $H_2O_2$
COG categories
J – Translation, ribosomal structure and biogenesis
A – RNA processing and modification
K – Transcription
L – Replication, recombination and repair
B – Chromatin structure and dynamics
D – Cell cycle control, cell division, chromosome partitioning
Y – Nuclear structure
V – Defense mechanisms
T – Signal transduction mechanisms
M – Cell wall/membrane/envelope biogenesis
N – Cell motility
Z – Cytoskeleton
W – Extracellular structures
U – Intracellular trafficking, secretion, and vesicular transport
O – Posttranslational modification, protein turnover, chaperones
X – Mobilome: prophages, transposons
C – Energy production and conversion
G – Carbohydrate transport and metabolism
E – Amino acid transport and metabolism
F – Nucleotide transport and metabolism
H – Coenzyme transport and metabolism
I – Lipid transport and metabolism
P – Inorganic ion transport and metabolism
Q – Secondary metabolites biosynthesis, transport and catabolism
R – General function prediction only
S – Function unknown
Up
Down
Up
Down
Up
Down
Fold enrichment
3
0
-3
-6
Proportion of DEGs
2 %
5 %
10 %
20 %
40 %
$-\log_{10}$(p-value)
$p = 10^{-1}$
$p = 10^{-2}$
$p = 10^{-4}$
B
50 μM $H_2O_2$
J
A
K
L
B
D
Y
V
T
M
N
Z
W
U
O
X
C
G
E
F
H
I
P
Q
R
S
Up
Down
Fold enrichment
2.5
0.0
-2.5
-5.0
Proportion of DEGs
2 %
5 %
10 %
$-\log_{10}$(p-value)
$p = 10^{-1}$
$p = 10^{-2}$
$p = 10^{-4}$
$p = 10^{-6}$
$p = 10^{-8}$


### Figure S2

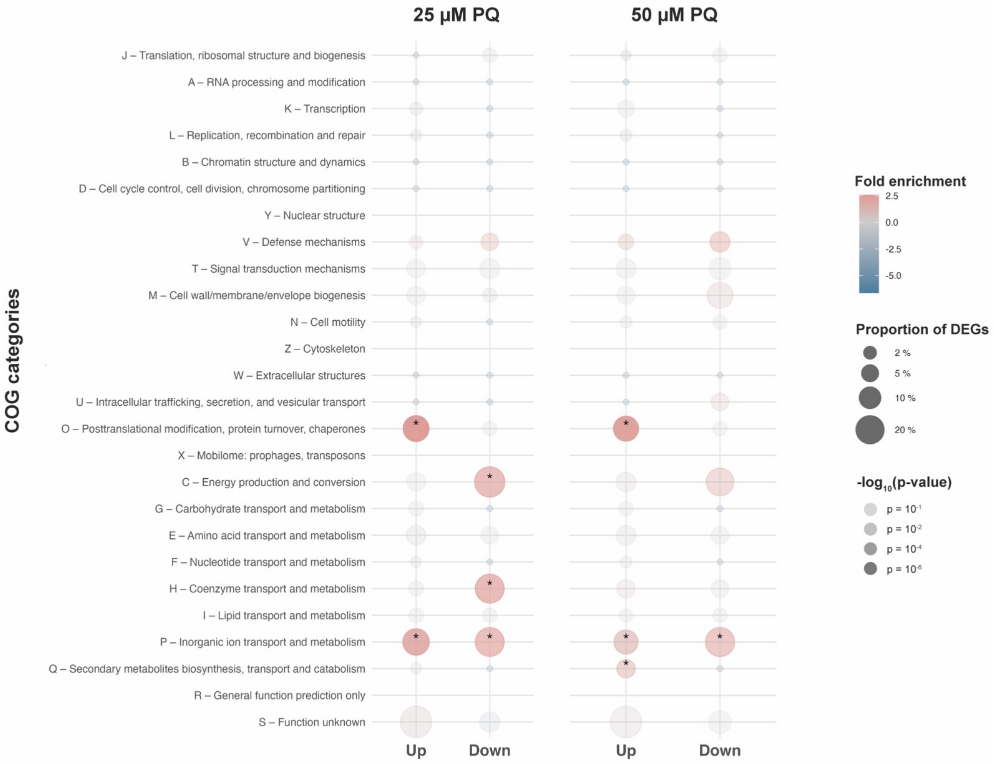

25 µM PQ
50 µM PQ
COG categories
J – Translation, ribosomal structure and biogenesis
A – RNA processing and modification
K – Transcription
L – Replication, recombination and repair
B – Chromatin structure and dynamics
D – Cell cycle control, cell division, chromosome partitioning
Y – Nuclear structure
V – Defense mechanisms
T – Signal transduction mechanisms
M – Cell wall/membrane/envelope biogenesis
N – Cell motility
Z – Cytoskeleton
W – Extracellular structures
U – Intracellular trafficking, secretion, and vesicular transport
O – Posttranslational modification, protein turnover, chaperones
X – Mobilome: prophages, transposons
C – Energy production and conversion
G – Carbohydrate transport and metabolism
E – Amino acid transport and metabolism
F – Nucleotide transport and metabolism
H – Coenzyme transport and metabolism
I – Lipid transport and metabolism
P – Inorganic ion transport and metabolism
Q – Secondary metabolites biosynthesis, transport and catabolism
R – General function prediction only
S – Function unknown
Up
Down
Up
Down
Fold enrichment
2.5
0.0
-2.5
-5.0
Proportion of DEGs
2 %
5 %
10 %
20 %
$-\log_{10}$(p-value)
$p = 10^{-1}$
$p = 10^{-2}$
$p = 10^{-4}$
$p = 10^{-6}$


**Figure S3**

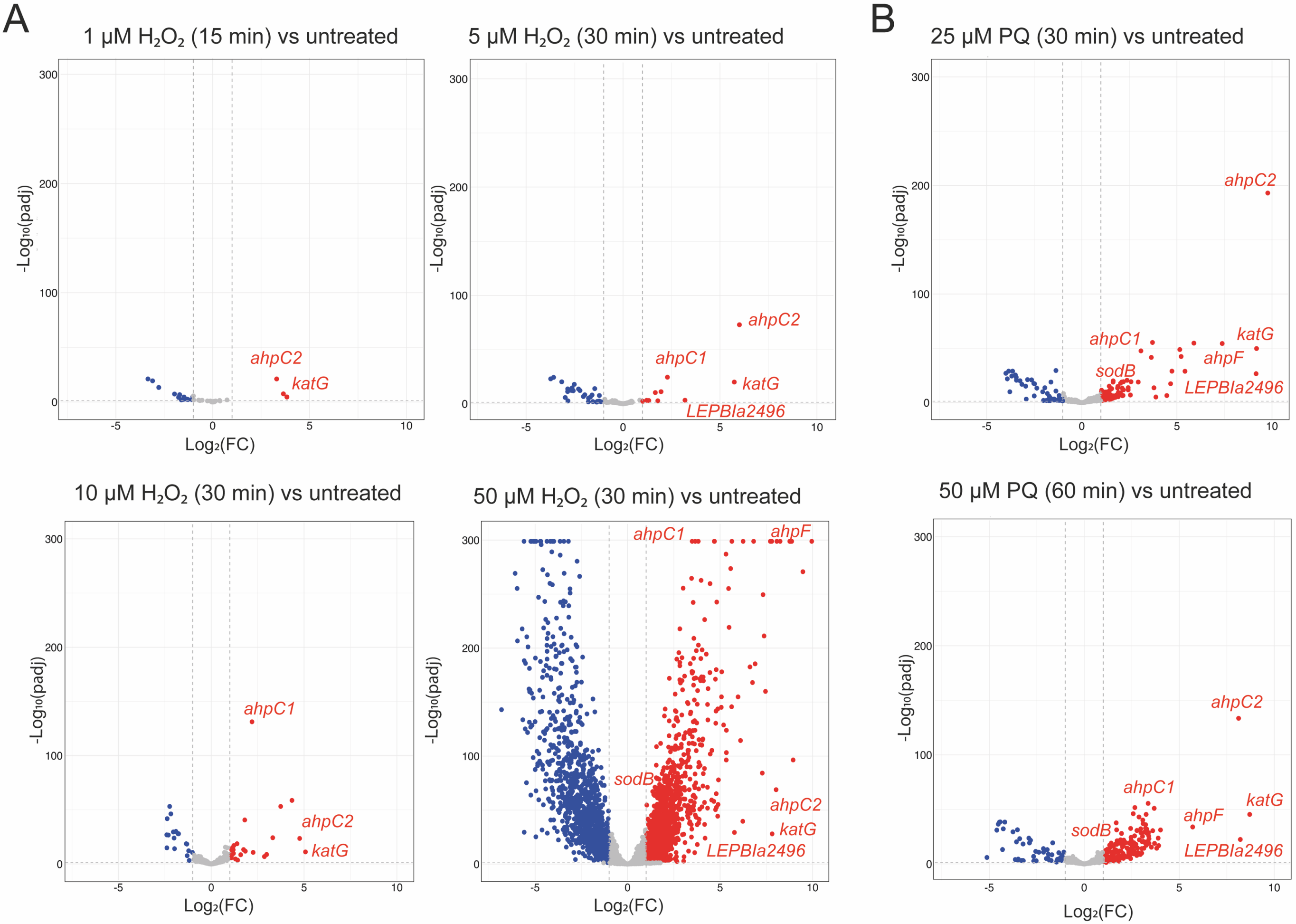

A
1 µM $H_2O_2$ (15 min) vs untreated
$-Log_{10}(padj)$
300
200
100
0
-5
0
5
10
$Log_2(FC)$
*ahpC2*
*katG*
5 µM $H_2O_2$ (30 min) vs untreated
$-Log_{10}(padj)$
300
200
100
0
-5
0
5
10
$Log_2(FC)$
*ahpC2*
*ahpC1*
*katG*
*LEPBIa2496*
10 µM $H_2O_2$ (30 min) vs untreated
$-Log_{10}(padj)$
300
200
100
0
-5
0
5
10
$Log_2(FC)$
*ahpC1*
*ahpC2*
*katG*
50 µM $H_2O_2$ (30 min) vs untreated
$-Log_{10}(padj)$
300
200
100
0
-5
0
5
10
$Log_2(FC)$
*ahpC1*
*ahpF*
*sodB*
*ahpC2*
*katG*
*LEPBIa2496*
B
25 µM PQ (30 min) vs untreated
$-Log_{10}(padj)$
300
200
100
0
-5
0
5
10
$Log_2(FC)$
*ahpC2*
*ahpC1*
*katG*
*ahpF*
*sodB*
*LEPBIa2496*
50 µM PQ (60 min) vs untreated
$-Log_{10}(padj)$
300
200
100
0
-5
0
5
10
$Log_2(FC)$
*ahpC2*
*ahpC1*
*katG*
*ahpF*
*sodB*
*LEPBIa2496*


**Figure S4**

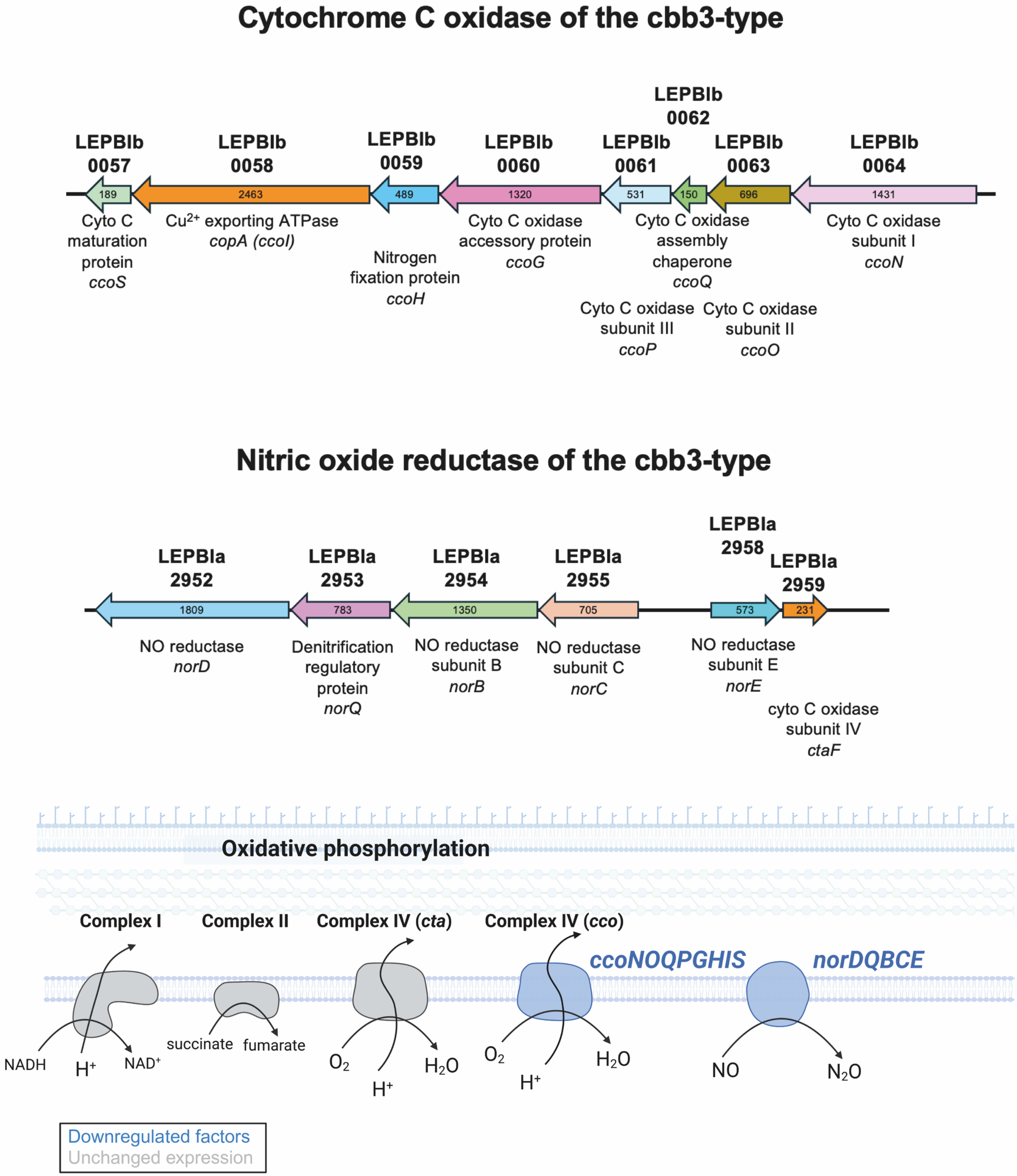


Cytochrome C oxidase of the cbb3-type
LEPBIb 0057
189
Cyto C maturation protein *ccoS*
LEPBIb 0058
2463
$Cu^{2+}$ exporting ATPase *copA (ccoI)*
LEPBIb 0059
489
Nitrogen fixation protein *ccoH*
LEPBIb 0060
1320
Cyto C oxidase accessory protein *ccoG*
LEPBIb 0061
531
Cyto C oxidase subunit III *ccoP*
LEPBIb 0062
150
Cyto C oxidase assembly chaperone *ccoQ*
LEPBIb 0063
696
Cyto C oxidase subunit II *ccoO*
LEPBIb 0064
1431
Cyto C oxidase subunit I *ccoN*
Nitric oxide reductase of the cbb3-type
LEPBIa 2952
1809
NO reductase *norD*
LEPBIa 2953
783
Denitrification regulatory protein *norQ*
LEPBIa 2954
1350
NO reductase subunit B *norB*
LEPBIa 2955
705
NO reductase subunit C *norC*
LEPBIa 2958
573
NO reductase subunit E *norE*
LEPBIa 2959
231
cyto C oxidase subunit IV *ctaF*
Oxidative phosphorylation
Complex I
NADH
$H^+$
$NAD^+$
Complex II
succinate
fumarate
Complex IV (*cta*)
$O_2$
$H^+$
$H_2O$
Complex IV (*cco*)
*ccoNOQPGHIS*
$O_2$
$H^+$
$H_2O$
*norDQBCE*
NO
$N_2O$
Downregulated factors
Unchanged expression


**Figure S5**

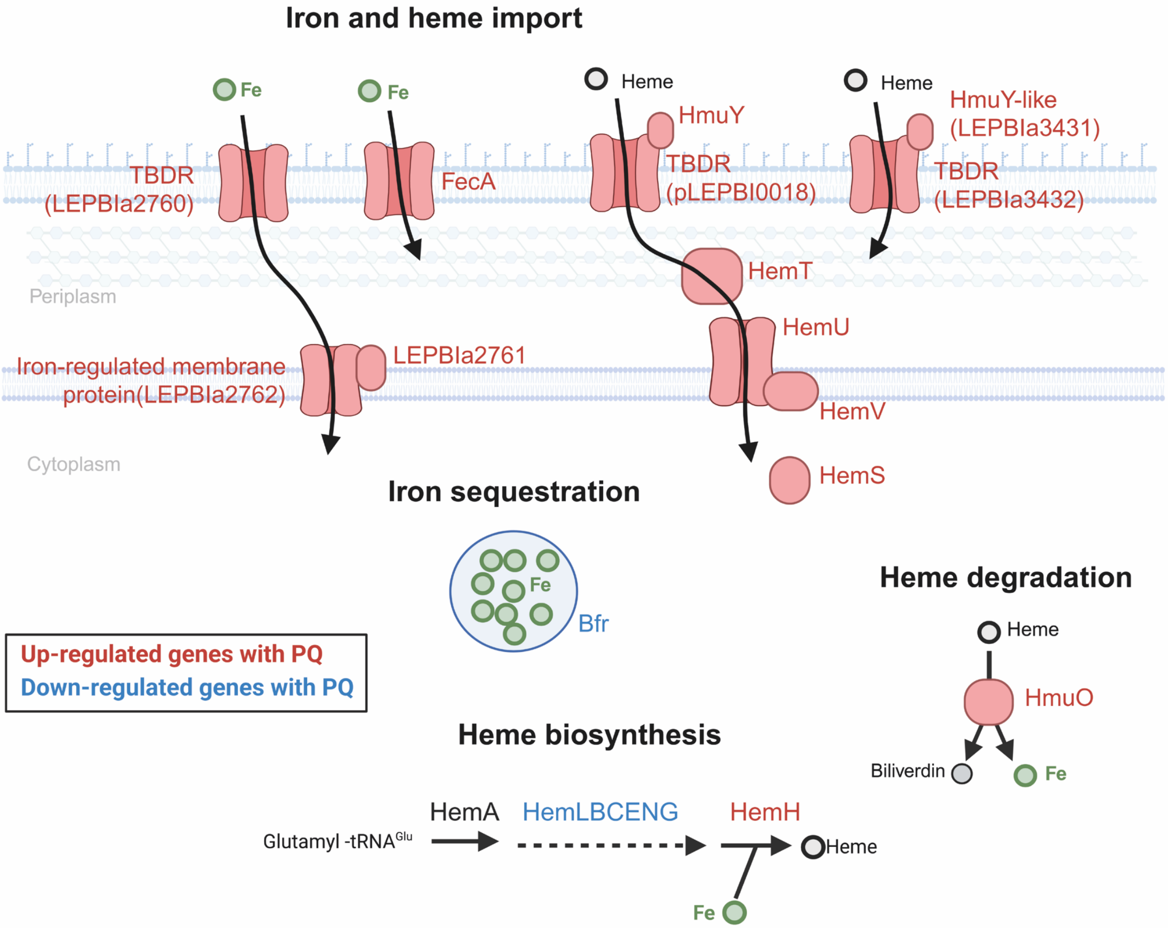

Iron and heme import
Fe
Fe
Heme
Heme
HmuY
HmuY-like (LEPBIa3431)
TBDR (LEPBIa2760)
FecA
TBDR (pLEPBI0018)
TBDR (LEPBIa3432)
HemT
Periplasm
HemU
LEPBIa2761
Iron-regulated membrane protein(LEPBIa2762)
HemV
Cytoplasm
HemS
Iron sequestration
Fe
Bfr
Up-regulated genes with PQ
Down-regulated genes with PQ
Heme degradation
Heme
HmuO
Biliverdin
Fe
Heme biosynthesis
Glutamyl -$tRNA^{Glu}$
HemA
HemLBCENG
HemH
Heme
Fe


**Figure S6**

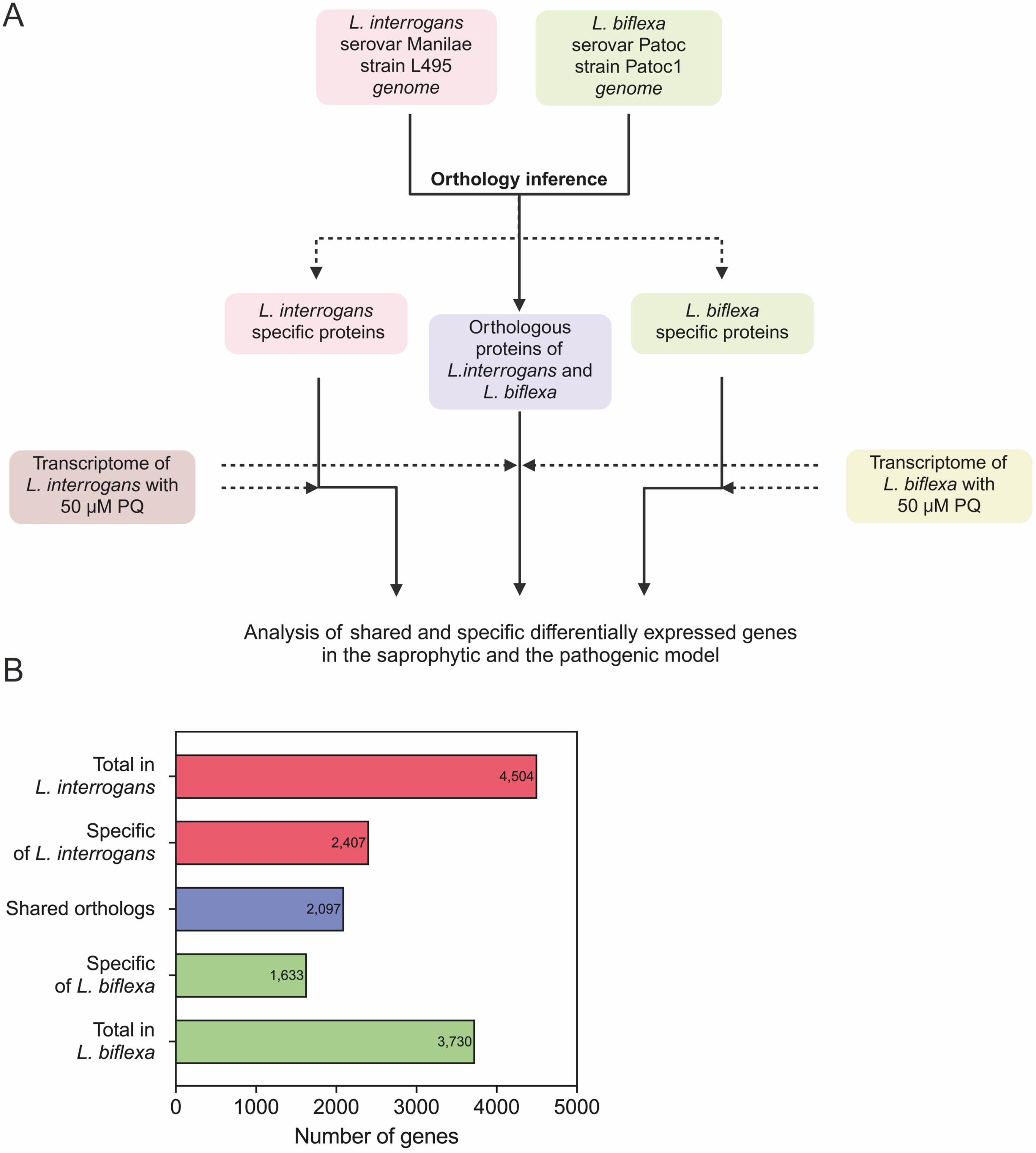

A
*L. interrogans* serovar Manilae strain L495 *genome*
*L. biflexa* serovar Patoc strain Patoc1 *genome*
**Orthology inference**
*L. interrogans* specific proteins
Orthologous proteins of *L.interrogans* and *L. biflexa*
*L. biflexa* specific proteins
Transcriptome of *L. interrogans* with 50 μM PQ
Transcriptome of *L. biflexa* with 50 μM PQ
Analysis of shared and specific differentially expressed genes in the saprophytic and the pathogenic model
B
Total in *L. interrogans* 4,504
Specific of *L. interrogans* 2,407
Shared orthologs 2,097
Specific of *L. biflexa* 1,633
Total in *L. biflexa* 3,730
0 1000 2000 3000 4000 5000
Number of genes


**Figure S7**

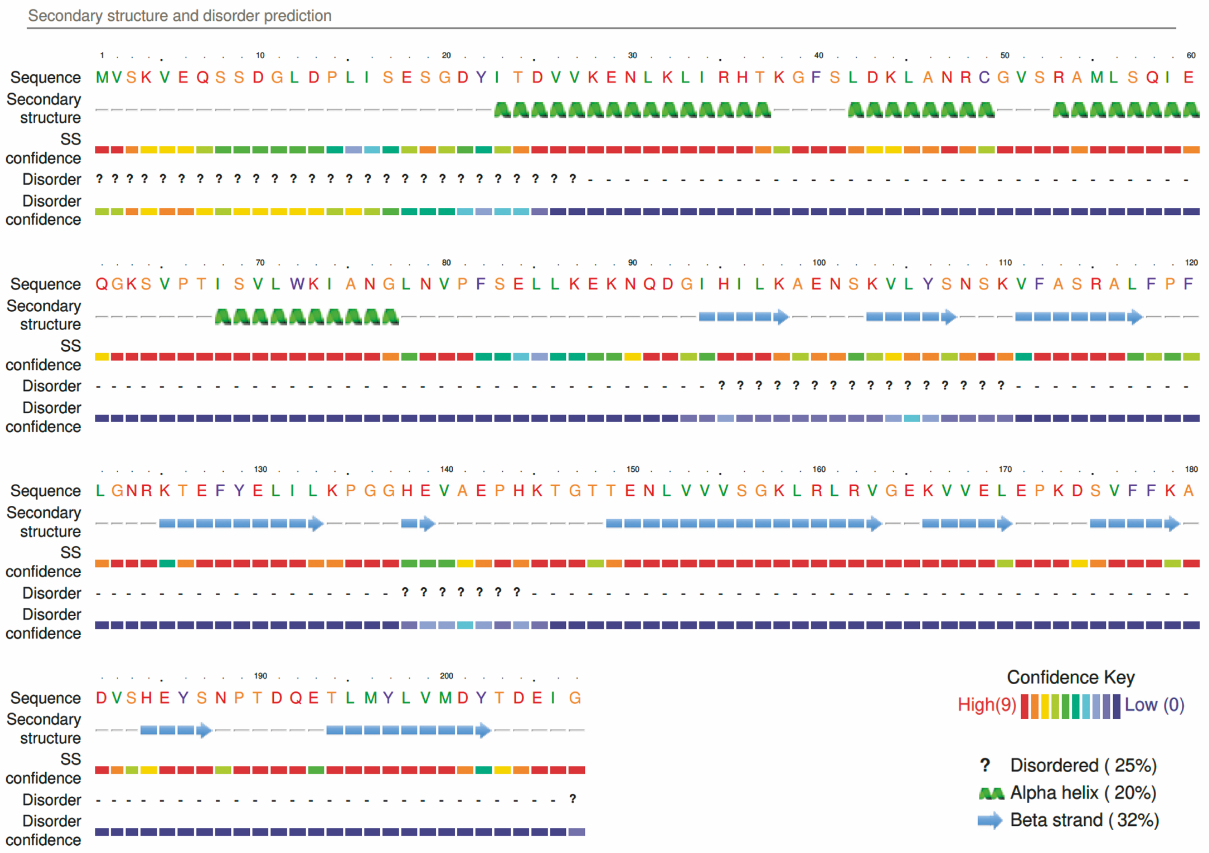

Secondary structure and disorder prediction

1 10 20 30 40 50 60
Sequence M V S K V E Q S S D G L D P L I S E S G D Y I T D V V K E N L K L I R H T K G F S L D K L A N R C G V S R A M L S Q I E
Secondary structure
SS confidence
Disorder ? ? ? ? ? ? ? ? ? ? ? ? ? ? ? ? ? ? ? ? ? ? ? ? ? ? ? - - - - - - - - - - - - - - - - - - - - - - - - - - - - - - - - -
Disorder confidence

70 80 90 100 110 120
Sequence Q G K S V P T I S V L W K I A N G L N V P F S E L L K E K N Q D G I H I L K A E N S K V L Y S N S K V F A S R A L F P F
Secondary structure
SS confidence
Disorder - - - - - - - - - - - - - - - - - - - - - - - - - - - - - - - - - - ? ? ? ? ? ? ? ? ? ? ? ? ? ? ? ? - - - - - - - - - -
Disorder confidence

130 140 150 160 170 180
Sequence L G N R K T E F Y E L I L K P G G H E V A E P H K T G T T E N L V V V S G K L R L R V G E K V V E L E P K D S V F F K A
Secondary structure
SS confidence
Disorder - - - - - - - - - - - - - - - - - ? ? ? ? ? ? ? - - - - - - - - - - - - - - - - - - - - - - - - - - - - - - - - - - - -
Disorder confidence

190 200
Sequence D V S H E Y S N P T D Q E T L M Y L V M D Y T D E I G
Secondary structure
SS confidence
Disorder - - - - - - - - - - - - - - - - - - - - - - - - - - ?
Disorder confidence

Confidence Key
High(9) Low (0)
? Disordered ( 25%)
Alpha helix ( 20%)
Beta strand ( 32%)


**Figure S8**

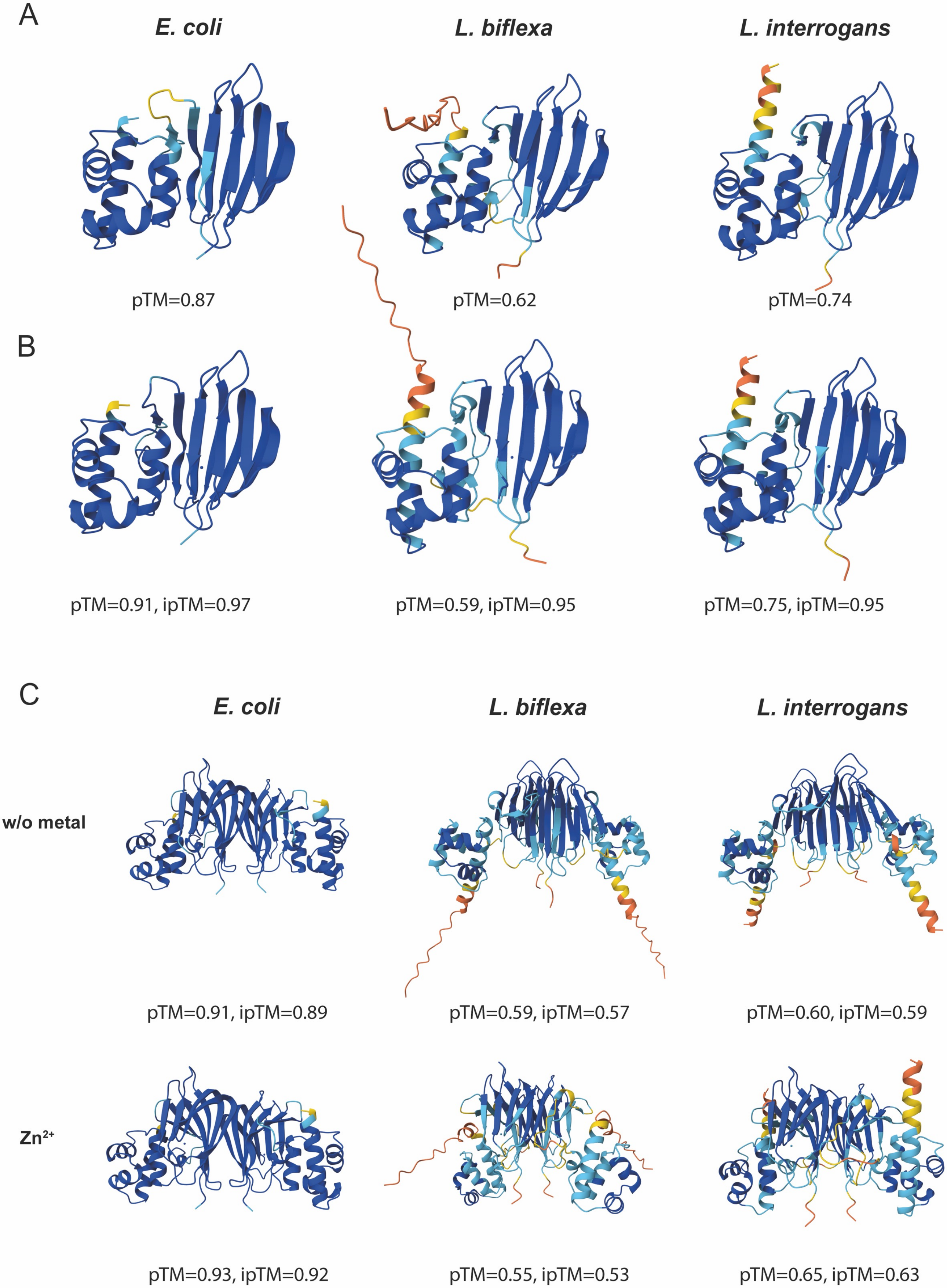

A
E. coli
L. biflexa
L. interrogans
pTM=0.87
pTM=0.62
pTM=0.74
B
pTM=0.91, ipTM=0.97
pTM=0.59, ipTM=0.95
pTM=0.75, ipTM=0.95
C
E. coli
L. biflexa
L. interrogans
w/o metal
pTM=0.91, ipTM=0.89
pTM=0.59, ipTM=0.57
pTM=0.60, ipTM=0.59
$Zn^{2+}$
pTM=0.93, ipTM=0.92
pTM=0.55, ipTM=0.53
pTM=0.65, ipTM=0.63


**Figure S9**

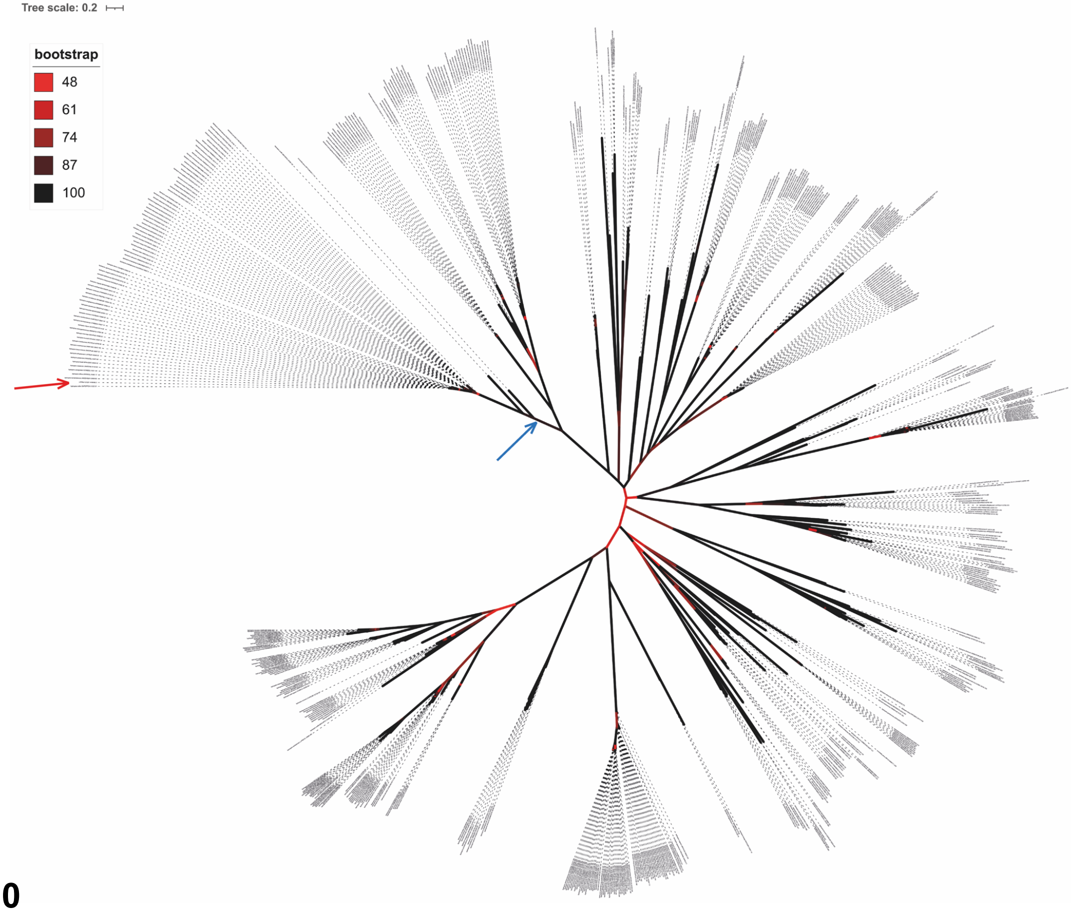


**Figure S10**

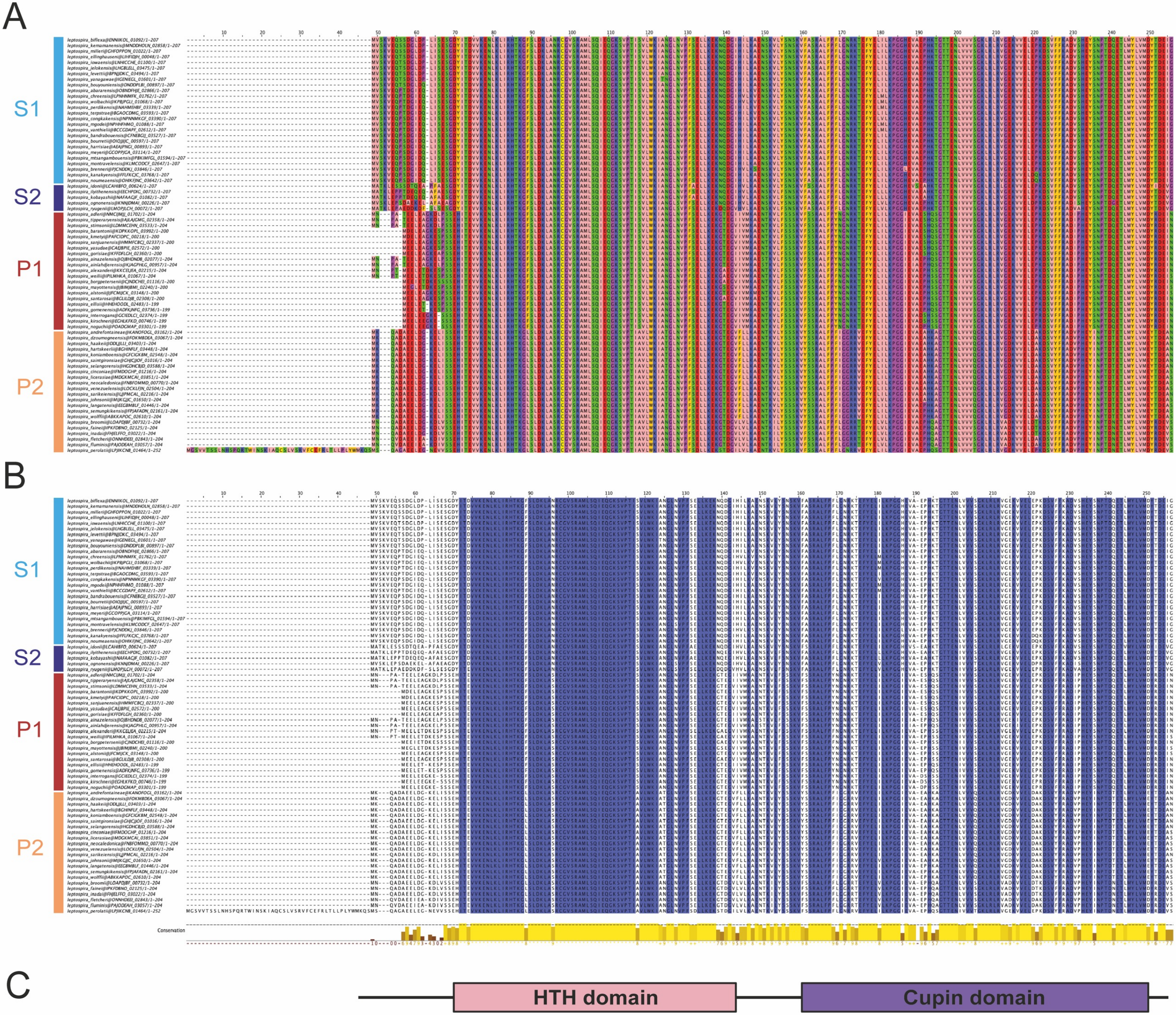

A
10 20 30 40 50 60 70 80 90 100 110 120 130 140 150 160 170 180 190 200 210 220 230 240 250
S1
leptospira_biflexa@ENNIIKOL_01092/1-207
leptospira_kemamanensis@MNDDHOLN_02858/1-207
leptospira_milleri@GHFOPPON_01022/1-207
leptospira_ellinghauseni@LIHFIDJH_00048/1-207
leptospira_iowaensis@LNHICCHE_01100/1-207
leptospira_jelokensis@LHGBLELL_03475/1-207
leptospira_levettii@BPNJJDKC_03494/1-207
leptospira_yanagawae@IGENIEGL_01601/1-207
leptospira_bouyouniensis@DNDDPLBI_00897/1-207
leptospira_abararensis@OBNDFHJE_02866/1-207
leptospira_chreensis@LPNHNMFK_01762/1-207
leptospira_wolbachii@KPBJPGLI_01068/1-207
leptospira_perdikensis@NAHMEHBF_03339/1-207
leptospira_terpstrae@BGAOCDMG_03593/1-207
leptospira_congkakensis@NPNNMKGF_03390/1-207
leptospira_mgodei@NPHHFHMO_01088/1-207
leptospira_vanthielii@BCCGDAPF_02612/1-207
leptospira_bandrabouensis@CFNEBGIJ_03527/1-207
leptospira_bourretii@OIOJJIJC_00597/1-207
leptospira_harrisiae@AEAJPNGI_00893/1-207
leptospira_meyeri@GCOPPJGA_03114/1-207
leptospira_mtsangambouensis@PBKIMFGL_01594/1-207
leptospira_montravelensis@KLMCODCF_02647/1-207
leptospira_brenneri@PJCNDDKJ_03846/1-207
leptospira_kanakyensis@FFLFKCJC_03768/1-207
leptospira_noumeaensis@OHIKFJNC_03642/1-207
S2
leptospira_idonii@LCAHIBFO_00624/1-207
leptospira_ilyithenensis@EECHPDIG_00732/1-207
leptospira_kobayashii@NAFAAGJF_01082/1-207
leptospira_ognonensis@KNNJDMAI_00226/1-207
leptospira_ryugenii@LMOPJLCH_00072/1-207
P1
leptospira_adleri@NMCIJMJJ_01702/1-204
leptospira_tipperaryensis@AJLAJGMG_02358/1-204
leptospira_stimsonii@LDMMCEHN_03533/1-204
leptospira_barantonii@KDPKKOPL_03992/1-200
leptospira_kmetyi@PAFCIDPC_00218/1-200
leptospira_sanjuanensis@HMMFCBCJ_02337/1-200
leptospira_yasudae@CAEJBPIE_02572/1-200
leptospira_gorisiae@KFFDFLGH_02360/1-200
leptospira_ainazelensis@OJBHDNDB_02077/1-204
leptospira_ainlahdjerensis@KJAGPHLG_00957/1-204
leptospira_alexanderi@KKCELJEA_02215/1-204
leptospira_weilii@IPILMHKA_01067/1-204
leptospira_borgpetersenii@CJNDCHEI_01116/1-200
leptospira_mayottensis@JBIMJBMI_02240/1-200
leptospira_alstonii@JFCMIJCK_03148/1-200
leptospira_santarosai@BGLILDJB_02308/1-200
leptospira_ellisii@HHEHOODL_02483/1-199
leptospira_gomenensis@ADFKJNFG_03736/1-199
leptospira_interrogans@GCIEDLCI_02374/1-199
leptospira_kirschneri@EGHLKFKD_00746/1-199
leptospira_noguchii@POADGMAP_03301/1-199
P2
leptospira_andrefontaineae@KANOFOGL_03162/1-204
leptospira_dzoumogneensis@FOKMBDEA_03067/1-204
leptospira_haakeii@DDLJJLLI_03403/1-204
leptospira_hartskeerlii@BGHINFLF_03448/1-204
leptospira_koniamboensis@GFCIGKBM_02548/1-204
leptospira_saintgironsiae@GHJCJJOF_01016/1-204
leptospira_selangorensis@HGDHCBJD_03588/1-204
leptospira_cinconiae@IFMDOGHP_01216/1-204
leptospira_licerasiae@MDGKMCAI_03851/1-204
leptospira_neocaledonica@FNBFOMMD_00770/1-204
leptospira_venezuelensis@LOCKLFJN_02504/1-204
leptospira_sarikeiensis@LJJPMCAL_02216/1-204
leptospira_johnsonii@MIJKGJJC_01650/1-204
leptospira_langatensis@EEGBMBLF_01446/1-204
leptospira_semungkikensis@FPJAFADN_02161/1-204
leptospira_wolffii@ABKKAPOC_02610/1-204
leptospira_broomii@LOAPDJBF_00732/1-204
leptospira_fainei@IPKFDBNO_02125/1-204
leptospira_inadai@FHJELFFO_03022/1-204
leptospira_fletcheri@ONNHDEEI_02843/1-204
leptospira_fluminis@PAJODEAH_03057/1-204
leptospira_perolatii@LPJIKCNB_01464/1-252
B
10 20 30 40 50 60 70 80 90 100 110 120 130 140 150 160 170 180 190 200 210 220 230 240 250
S1
leptospira_biflexa@ENNIIKOL_01092/1-207
leptospira_kemamanensis@MNDDHOLN_02858/1-207
leptospira_milleri@GHFOPPON_01022/1-207
leptospira_ellinghauseni@LIHFIDJH_00048/1-207
leptospira_iowaensis@LNHICCHE_01100/1-207
leptospira_jelokensis@LHGBLELL_03475/1-207
leptospira_levettii@BPNJJDKC_03494/1-207
leptospira_yanagawae@IGENIEGL_01601/1-207
leptospira_bouyouniensis@DNDDPLBI_00897/1-207
leptospira_abararensis@OBNDFHJE_02866/1-207
leptospira_chreensis@LPNHNMFK_01762/1-207
leptospira_wolbachii@KPBJPGLI_01068/1-207
leptospira_perdikensis@NAHMEHBF_03339/1-207
leptospira_terpstrae@BGAOCDMG_03593/1-207
leptospira_congkakensis@NPNNMKGF_03390/1-207
leptospira_mgodei@NPHHFHMO_01088/1-207
leptospira_vanthielii@BCCGDAPF_02612/1-207
leptospira_bandrabouensis@CFNEBGIJ_03527/1-207
leptospira_bourretii@OIOJJIJC_00597/1-207
leptospira_harrisiae@AEAJPNGI_00893/1-207
leptospira_meyeri@GCOPPJGA_03114/1-207
leptospira_mtsangambouensis@PBKIMFGL_01594/1-207
leptospira_montravelensis@KLMCODCF_02647/1-207
leptospira_brenneri@PJCNDDKJ_03846/1-207
leptospira_kanakyensis@FFLFKCJC_03768/1-207
leptospira_noumeaensis@OHIKFJNC_03642/1-207
S2
leptospira_idonii@LCAHIBFO_00624/1-207
leptospira_ilyithenensis@EECHPDIG_00732/1-207
leptospira_kobayashii@NAFAAGJF_01082/1-207
leptospira_ognonensis@KNNJDMAI_00226/1-207
leptospira_ryugenii@LMOPJLCH_00072/1-207
P1
leptospira_adleri@NMCIJMJJ_01702/1-204
leptospira_tipperaryensis@AJLAJGMG_02358/1-204
leptospira_stimsonii@LDMMCEHN_03533/1-204
leptospira_barantonii@KDPKKOPL_03992/1-200
leptospira_kmetyi@PAFCIDPC_00218/1-200
leptospira_sanjuanensis@HMMFCBCJ_02337/1-200
leptospira_yasudae@CAEJBPIE_02572/1-200
leptospira_gorisiae@KFFDFLGH_02360/1-200
leptospira_ainazelensis@OJBHDNDB_02077/1-204
leptospira_ainlahdjerensis@KJAGPHLG_00957/1-204
leptospira_alexanderi@KKCELJEA_02215/1-204
leptospira_weilii@IPILMHKA_01067/1-204
leptospira_borgpetersenii@CJNDCHEI_01116/1-200
leptospira_mayottensis@JBIMJBMI_02240/1-200
leptospira_alstonii@JFCMIJCK_03148/1-200
leptospira_santarosai@BGLILDJB_02308/1-200
leptospira_ellisii@HHEHOODL_02483/1-199
leptospira_gomenensis@ADFKJNFG_03736/1-199
leptospira_interrogans@GCIEDLCI_02374/1-199
leptospira_kirschneri@EGHLKFKD_00746/1-199
leptospira_noguchii@POADGMAP_03301/1-199
P2
leptospira_andrefontaineae@KANOFOGL_03162/1-204
leptospira_dzoumogneensis@FOKMBDEA_03067/1-204
leptospira_haakeii@DDLJJLLI_03403/1-204
leptospira_hartskeerlii@BGHINFLF_03448/1-204
leptospira_koniamboensis@GFCIGKBM_02548/1-204
leptospira_saintgironsiae@GHJCJJOF_01016/1-204
leptospira_selangorensis@HGDHCBJD_03588/1-204
leptospira_cinconiae@IFMDOGHP_01216/1-204
leptospira_licerasiae@MDGKMCAI_03851/1-204
leptospira_neocaledonica@FNBFOMMD_00770/1-204
leptospira_venezuelensis@LOCKLFJN_02504/1-204
leptospira_sarikeiensis@LJJPMCAL_02216/1-204
leptospira_johnsonii@MIJKGJJC_01650/1-204
leptospira_langatensis@EEGBMBLF_01446/1-204
leptospira_semungkikensis@FPJAFADN_02161/1-204
leptospira_wolffii@ABKKAPOC_02610/1-204
leptospira_broomii@LOAPDJBF_00732/1-204
leptospira_fainei@IPKFDBNO_02125/1-204
leptospira_inadai@FHJELFFO_03022/1-204
leptospira_fletcheri@ONNHDEEI_02843/1-204
leptospira_fluminis@PAJODEAH_03057/1-204
leptospira_perolatii@LPJIKCNB_01464/1-252
Conservation
C
HTH domain
Cupin domain


**Figure S11**

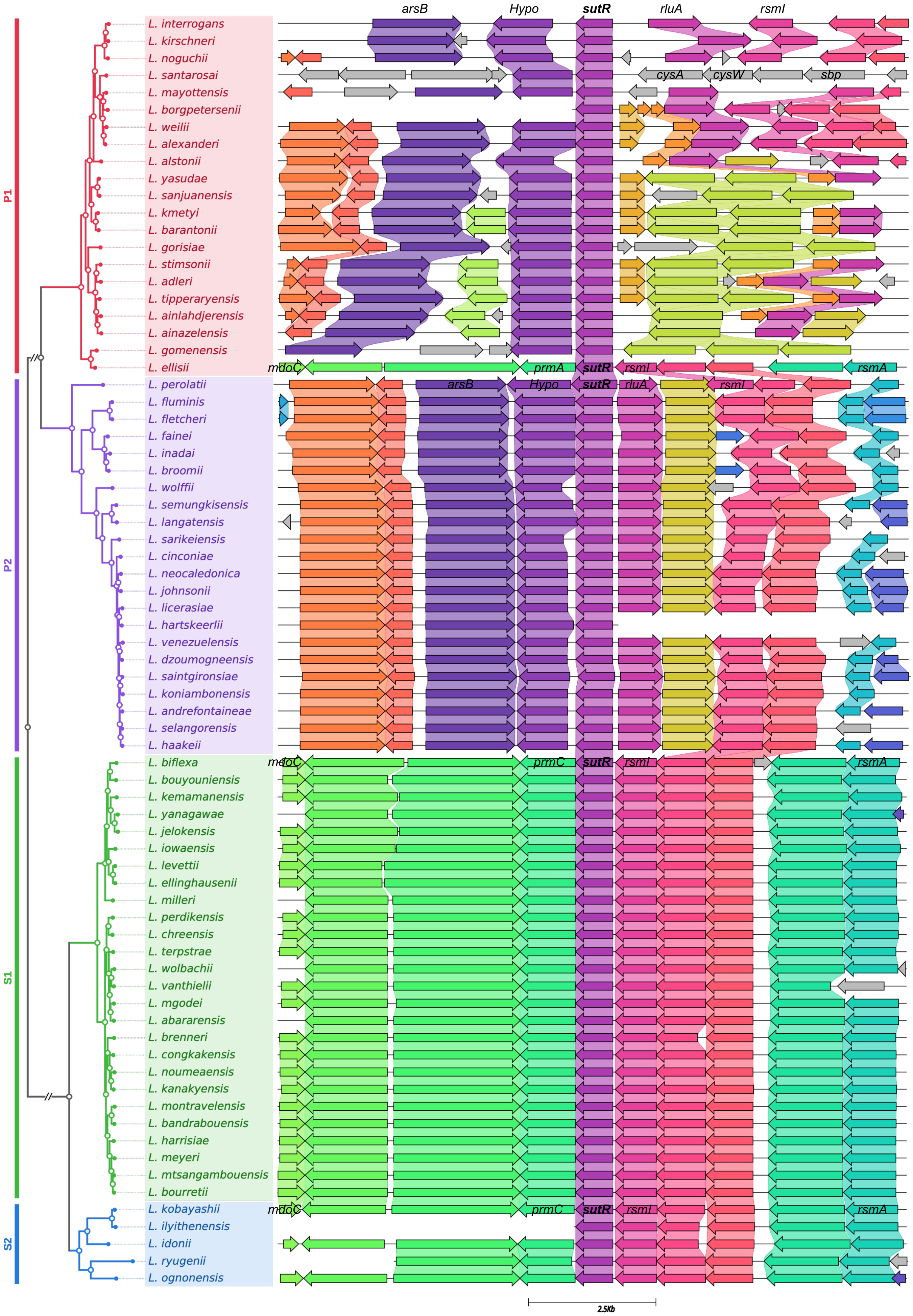

P1
arsB
Hypo
sutR
rluA
rsmI
L. interrogans
L. kirschneri
L. noguchii
L. santarosai
cysA
cysW
sbp
L. mayottensis
L. borgpetersenii
L. weilii
L. alexanderi
L. alstonii
L. yasudae
L. sanjuanensis
L. kmetyi
L. barantonii
L. gorisiae
L. stimsonii
L. adleri
L. tipperaryensis
L. ainlahdjerensis
L. ainazelensis
L. gomenensis
L. ellisii
mdoC
prmA
sutR
rsmI
rsmA
P2
L. perolatii
arsB
Hypo
sutR
rluA
rsmI
L. fluminis
L. fletcheri
L. fainei
L. inadai
L. broomii
L. wolffii
L. semungkisensis
L. langatensis
L. sarikeiensis
L. cinconiae
L. neocaledonica
L. johnsonii
L. licerasiae
L. hartskeerlii
L. venezuelensis
L. dzoumogneensis
L. saintgironsiae
L. koniambonensis
L. andrefontaineae
L. selangorensis
L. haakeii
S1
L. biflexa
mdoC
prmC
sutR
rsmI
rsmA
L. bouyouniensis
L. kemamanensis
L. yanagawae
L. jelokensis
L. iowaensis
L. levettii
L. ellinghausenii
L. milleri
L. perdikensis
L. chreensis
L. terpstrae
L. wolbachii
L. vanthielii
L. mgodei
L. abararensis
L. brenneri
L. congkakensis
L. noumeaensis
L. kanakyensis
L. montravelensis
L. bandrabouensis
L. harrisiae
L. meyeri
L. mtsangambouensis
L. bourretii
S2
L. kobayashii
mdoC
prmC
sutR
rsmI
rsmA
L. ilyithenensis
L. idonii
L. ryugenii
L. ognonensis
2.5Kb


**Figure S12**

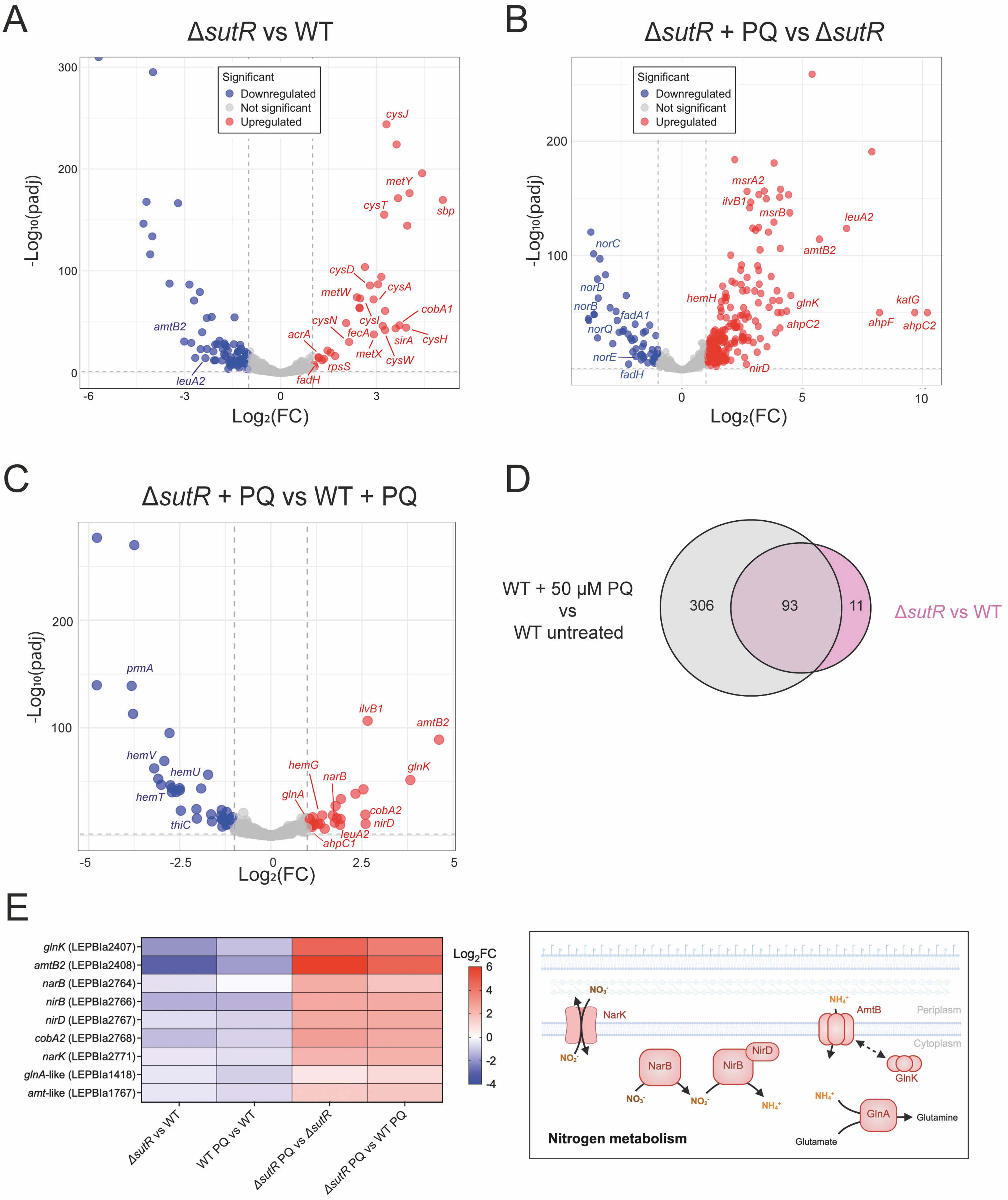

A
Δ*sutR* vs WT
-$Log_{10}$(padj)
300
200
100
0
Significant
Downregulated
Not significant
Upregulated
*cysJ*
*metY*
*cysT*
*sbp*
*cysD*
*metW*
*cysA*
*cobA1*
*cysN*
*cysI*
*acrA*
*fecA*
*sirA*
*cysH*
*metX*
*cysW*
*rpsS*
*fadH*
*amtB2*
*leuA2*
-6
-3
0
3
$Log_2$(FC)
B
Δ*sutR* + PQ vs Δ*sutR*
-$Log_{10}$(padj)
200
100
Significant
Downregulated
Not significant
Upregulated
*msrA2*
*ilvB1*
*msrB*
*leuA2*
*amtB2*
*hemH*
*glnK*
*katG*
*ahpC2*
*ahpF*
*ahpC2*
*nirD*
*norC*
*norD*
*norB*
*fadA1*
*norQ*
*norE*
*fadH*
0
5
10
$Log_2$(FC)
C
Δ*sutR* + PQ vs WT + PQ
-$Log_{10}$(padj)
200
100
*prmA*
*hemV*
*hemU*
*hemT*
*thiC*
*ilvB1*
*amtB2*
*hemG*
*glnK*
*narB*
*glnA*
*cobA2*
*nirD*
*leuA2*
*ahpC1*
-5
-2.5
0
2.5
5
$Log_2$(FC)
D
WT + 50 µM PQ vs WT untreated
306
93
11
Δ*sutR* vs WT
E
*glnK* (LEPBIa2407)
*amtB2* (LEPBIa2408)
*narB* (LEPBIa2764)
*nirB* (LEPBIa2766)
*nirD* (LEPBIa2767)
*cobA2* (LEPBIa2768)
*narK* (LEPBIa2771)
*glnA*-like (LEPBIa1418)
*amt*-like (LEPBIa1767)
Δ*sutR* vs WT
WT PQ vs WT
Δ*sutR* PQ vs Δ*sutR*
Δ*sutR* PQ vs WT PQ
$Log_2$FC
6
4
2
0
-2
-4
$NO_3^-$
NarK
$NO_2^-$
NarB
$NO_3^-$
$NO_2^-$
NirB
NirD
$NH_4^+$
$NH_4^+$
AmtB
Periplasm
Cytoplasm
GlnK
$NH_4^+$
GlnA
Glutamine
Glutamate
**Nitrogen metabolism**


**Figure S13**

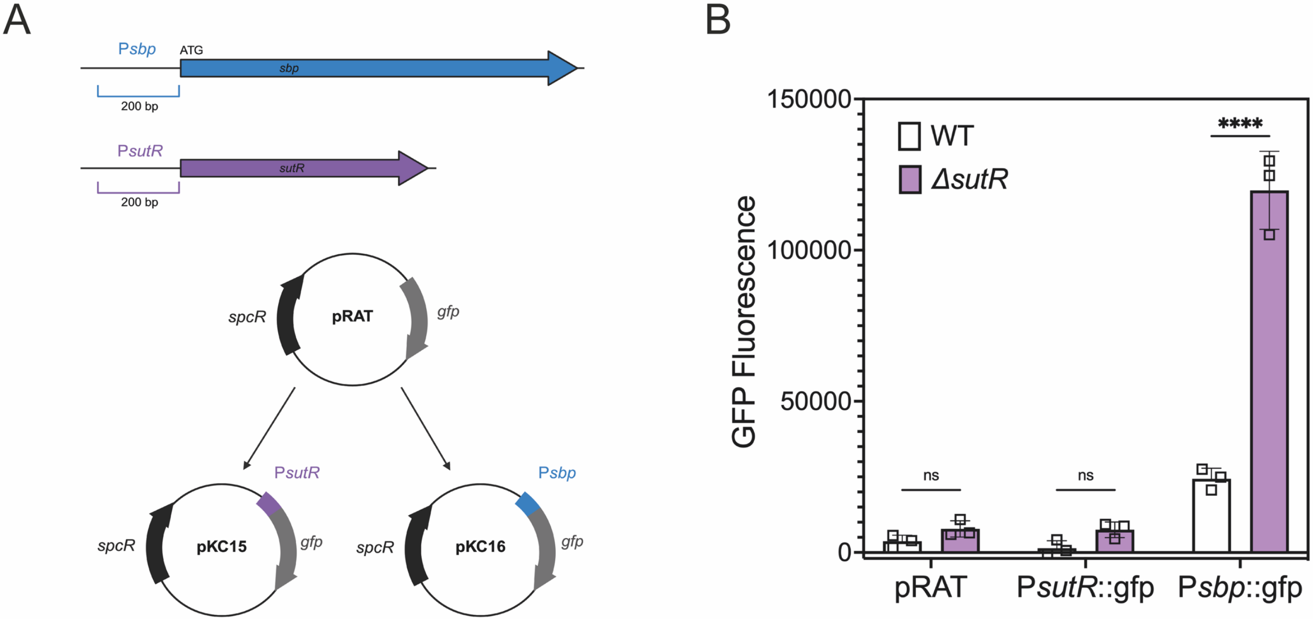

A
P*sbp*
ATG
*sbp*
200 bp
P*sutR*
*sutR*
200 bp
*spcR*
**pRAT**
*gfp*
P*sutR*
*spcR*
**pKC15**
*gfp*
P*sbp*
*spcR*
**pKC16**
*gfp*
B
GFP Fluorescence
150000
100000
50000
0
WT
*ΔsutR*
ns
ns
****
pRAT
P*sutR*::gfp
P*sbp*::gfp


**Figure S14**

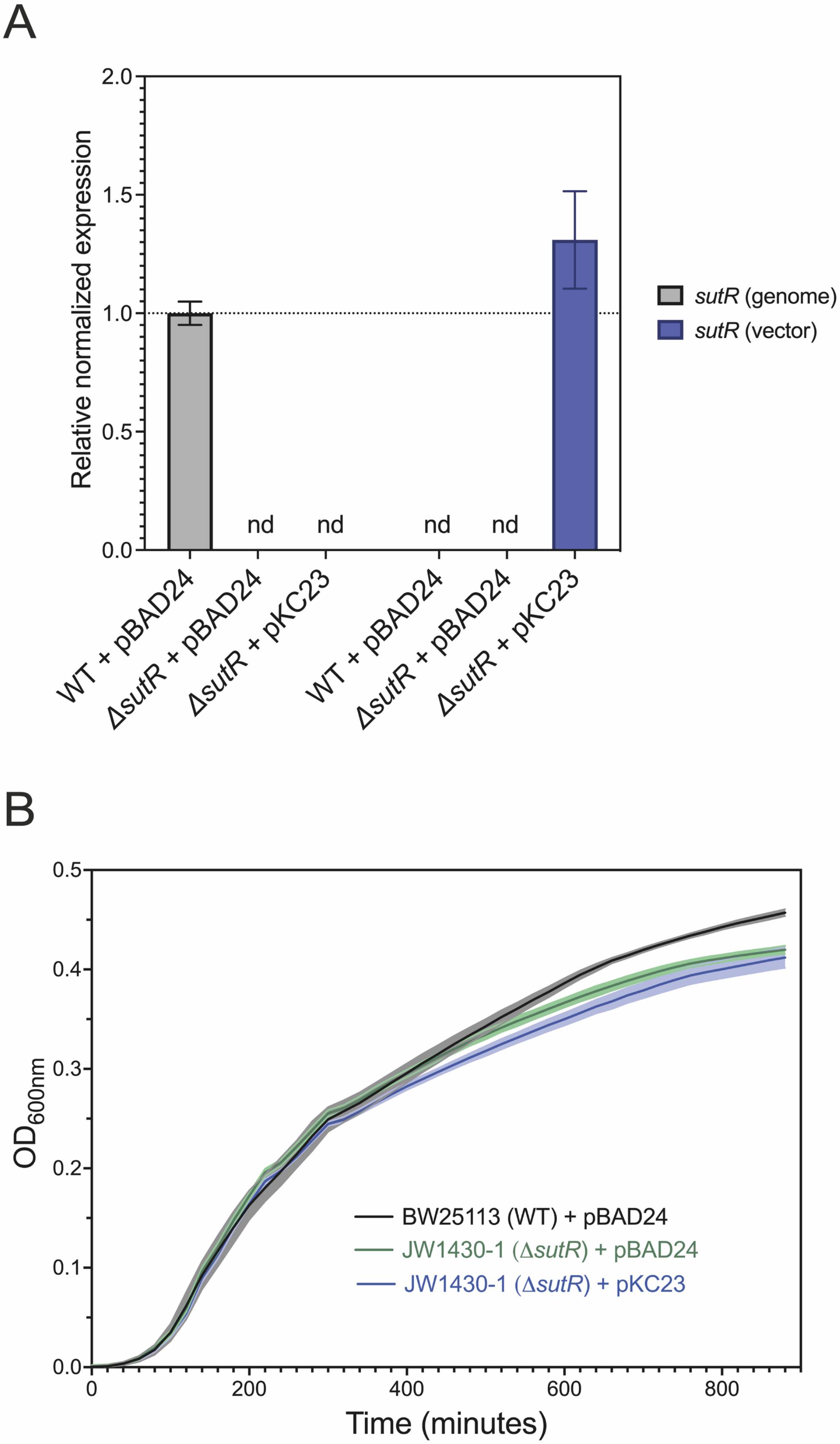


A
Relative normalized expression
2.0
1.5
1.0
0.5
0.0
nd
nd
nd
nd
WT + pBAD24
Δ*sutR* + pBAD24
Δ*sutR* + pKC23
WT + pBAD24
Δ*sutR* + pBAD24
Δ*sutR* + pKC23
*sutR* (genome)
*sutR* (vector)
B
$OD_{600nm}$
0.5
0.4
0.3
0.2
0.1
0.0
0
200
400
600
800
Time (minutes)
BW25113 (WT) + pBAD24
JW1430-1 (Δ*sutR*) + pBAD24
JW1430-1 (Δ*sutR*) + pKC23


**Figure S15**

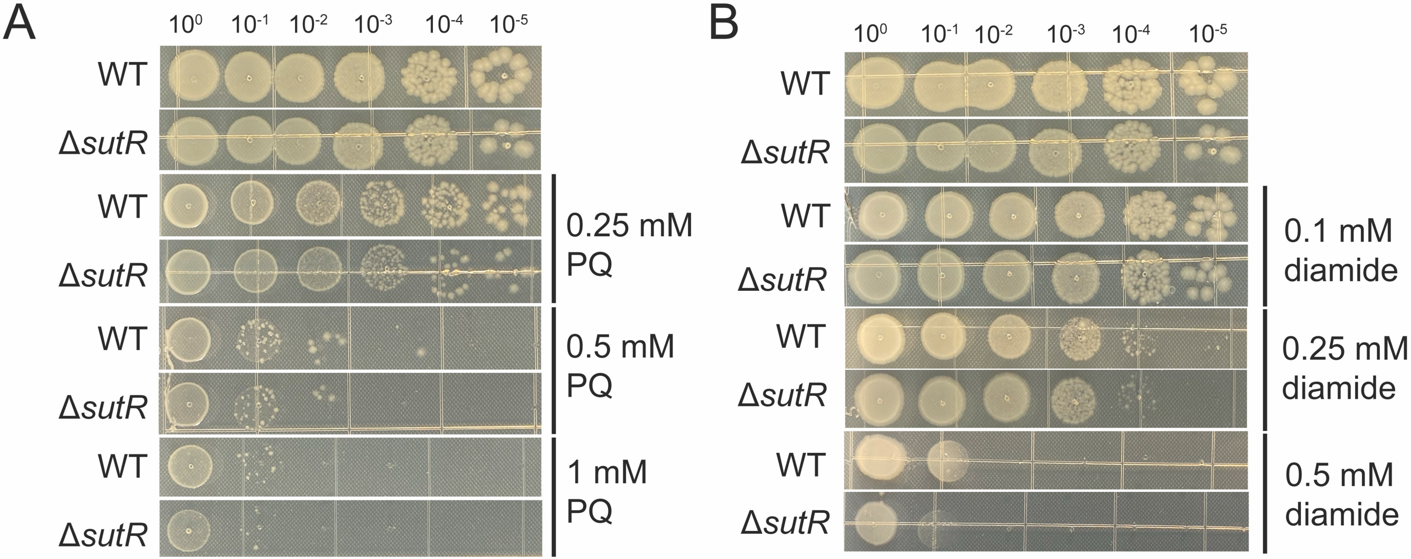

A
$10^{0}$ $10^{-1}$ $10^{-2}$ $10^{-3}$ $10^{-4}$ $10^{-5}$
WT
Δ*sutR*
WT
Δ*sutR*
0.25 mM PQ
WT
Δ*sutR*
0.5 mM PQ
WT
Δ*sutR*
1 mM PQ
B
$10^{0}$ $10^{-1}$ $10^{-2}$ $10^{-3}$ $10^{-4}$ $10^{-5}$
WT
Δ*sutR*
WT
Δ*sutR*
0.1 mM diamide
WT
Δ*sutR*
0.25 mM diamide
WT
Δ*sutR*
0.5 mM diamide


**Figure S16**

### SUPPLEMENTARY INFORMATION

#### Experimental Procedures

##### Determination of *Leptospira* viability upon ROS exposure

Exponentially growing *L. biflexa* serovar Patoc strain Patoc 1 Paris were normalized at an $OD_{420}$ of 0.2 and exposed to different doses of $H_2O_2$ or paraquat (PQ) as indicated in the figure legends. After exposure, the cultures were diluted in EMJH medium and plated on solid EMJH medium to determine the colony forming units (CFUs). After one week of incubation at 30°C, colonies were counted and percent survival (% of CFU) was calculated as the ratio of CFU for bacteria incubated in the presence of ROS to that of non-incubated bacteria.

##### COG-enrichment analyses

Genes from *L. biflexa* serovar Patoc strain Patoc1 with valid COG annotations were classified as upregulated and downregulated using $|Log_2FC|>1$ and $p_{adj}<0.05$ thresholds. Enrichment of COG categories among upregulated and downregulated genes was assessed using one-sided Fisher’s exact tests, comparing each category to the full set of annotated genes as background. *P*-values were corrected for multiple testing using the Benjamini-Hochberg method. Results were summarized using odds ratios and proportions of differentially expressed genes per category and visualized in Rstudio Version 2024.04.2+764.

##### *In silico* analyses of SutR

Analyses of secondary structures of *L. biflexa* SutR was done using Phyre v2.2 (1). 3D structure and dimer prediction of *Escherichia coli*, *L. biflexa* and *L. interrogans* SutR orthologs was performed using the Alphafold server (https://alphafoldserver.com/) (2). Multiple sequence alignments of leptospiral homologs were visualized with Jalview v2.11.5.1 (3).

#### Cloning of the *sutR* and *sbp* promoters in the pRAT724 vector

*SutR* (LEPBIa1121) and *sbp* (LEPBIa1188) promoter regions (P*sutR* and P*sbp,* respectively, 200 bp upstream the start codon of the ORF) were cloned in fusion with a *gfp* reporter gene in the pRAT724 vector (4) by a restriction-free cloning method as described elsewhere (5). Briefly, P*sutR* and P*sbp* were amplified in a first PCR using specific primers (Table S8), then the amplicon served as primers for a second PCR with the pRAT724 vector used as template. The native vectors were digested by DpnI, and the resulting vectors (pKC15 and pKC16, for P*sutR* and P*sbp*, respectively, Table S7), were cloned in *E. coli* π1. The pKC15 and pKC16 plasmids were sequenced by Plasmidsaurus using Oxford Nanopore Technologies with custom analysis and annotation. These plasmids were introduced in *L. biflexa* WT and Δ*sutR* mutant strains using *E. coli* β2163 conjugating strain as described elsewhere (6). Conjugants were selected on EMJH solid medium supplemented with spectinomycin, and resistant colonies were maintained in liquid EMJH containing spectinomycin.

#### Fluorescence measurements of promoter fusions

*The L. biflexa* WT and Δ*sutR* mutant strains carrying the pKC15, the pKC16 or the empty pRAT724 vectors were grown in EMJH with spectinomycin until reaching the exponential phase ($OD_{420} \approx 0.2$). Bacterial cultures were then diluted in EMJH at $OD_{420}=0.2$ and distributed in a 96-well black, clear bottom plates for fluorescence measures. The GFP fluorescence was measured ($\lambda_{ex}=485$nm, $\lambda_{em}=528$nm) using a FLUOstar Omega microplate reader (BMG Labtech).

#### Gene expression measurement in *E. coli*

To verify the expression of *sutR* in the complemented *sutR* mutant strain of *E. coli*, exponentially growing bacteria from BW25115 + pBAD24, JW1430-1 + pBAD24 and JW1430-1 + pKC23 strains were harvested, resuspended in TRIzol lysis reagent (Thermo-Fisher Scientific) and stored at -80°C. Total RNAs were extracted from TRIzol-lysed bacterial samples using the RNeasy Minit Kit (Qiagen). DNAse treatment was then performed using RNAse-free Turbo DNA-free turbo kit (ThermoFisher Scientific). Reverse transcription (RT) of purified RNAs was performed by using the iScript cDNA synthesis kit (Bio-Rad), following manufacturer’s instruction. RT was followed by real-time cDNA amplification using the Ssofast Evagreen Supermix (Bio-Rad). Primers targeting the genomic version of *sutR*, the plasmid version of *sutR* (codon-optimized in pKC23) and *gyrB* are listed in Table S8. Reactions were performed with the CFX96 real-time PCR detection system (Bio-Rad). The relative gene expression levels were assessed according to the $2^{-\Delta\Delta ct}$ method using *gyrB* as reference gene.

#### Growth measurements in *E. coli*

To evaluate the growth of *E. coli* BW25115 + pBAD24, JW1430-1 + pBAD24 and JW1430-1 + pKC23, LB medium (containing 100 µg/mL ampicillin and 0.2% arabinose) was inoculated at 1:100 with bacterial overnight cultures. When the cultures reached late exponential phase, bacteria were seeded in LB medium (containing ampicillin and arabinose) at an initial $OD_{600}$=0.01 in a 96-well plate. Plates were incubated for several hours at 37°C without agitation in a TECAN Infinite® M Nano microplate reader. Growth was monitored by measurement of the $OD_{600}$ every 20 minutes, with a few seconds of agitation before the absorbance reading.

#### Determination of *E. coli* viability with oxidants

To determine survival of *E. coli,* exponentially growing cultures ($OD_{600} \approx 0.4$-0.5) in LB were normalized at OD=0.4 and diluted in tenfold serial steps up to the $10^{-7}$. 5 µl of each dilution was spotted on LB agar medium containing or not 0.25-1 mM paraquat or 0.1-0.5 mM diamide. Plates were incubated overnight at 37°C.

#### Supplementary Figure Legends

**Figure S1. Exposure of *L. biflexa* to different doses of reactive oxygen species for RNASeq analyses.**

(A) Survival upon exposure of *L. biflexa* to reactive oxygen species (ROS). Exponentially growing *L. biflexa* were exposed to the indicated doses of $H_2O_2$ or paraquat (PQ) for the indicated time. After exposure, cultures were plated on solid EMJH medium to determine the CFUs. The percentage of survival was determined by dividing the number of CFUs in ROS-treated samples by the number of CFUs in the untreated control samples. Data are means and SD of three independent biological replicates.

(B) Number of differentially expressed genes in ROS-exposed cultures. Number of differentially expressed genes (DEGs) (with a $|Log_2FC|>1$ and $padj<0.05$) were obtained by RNASeq comparing the transcriptomes of ROS-treated samples (in the condition indicated in (A)) with that of untreated control samples. The number of DEGs for each condition is indicated in the plot.

**Figure S2. Cluster of Orthologous Groups enrichment analyses upon exposure to $H_2O_2$.**

Cluster of Orthologous Groups (COG) enrichment analysis of up and down regulated genes upon exposure of *L. biflexa* to 1, 5, 10 µM (A) or 50 µM (B) $H_2O_2$. The fold of enrichment (expressed as Log2) is indicated by a color gradient from blue (lower values) to red (higher values). The proportion of differentially expressed genes (DEGs) is represented by the size of the symbols. The *p*-values are indicated by a shade gradient from light (higher values) to dark (lower values). The COG categories (with their corresponding letter code) are designated on the left of the panels. Asterisk indicates COG categories significantly enriched among DEGs (BH-adjusted $p < 0.05$).

**Figure S3. Cluster of Orthologous Groups enrichment analyses upon exposure to paraquat.**

COG enrichment analysis of up and down regulated genes (DEGs) upon exposure of *L. biflexa* to 25 or 50 µM paraquat (PQ) as described in Figure S2.

**Figure S4. Differentially expressed genes upon exposure of *L. biflexa* to $H_2O_2$ and paraquat.** Volcano representation of the differentially expressed genes (DEGs) in the presence of 1, 5, 10 or 50 µM $H_2O_2$ (A) or 25 or 50 µM paraquat (PQ) (B). Differential expressions are expressed as $Log_2FC$ of ROS-treated versus untreated control samples. Significantly downregulated and upregulated ORFs (with a $|Log_2FC|>1$ and $padj<0.05$, indicated by vertical and horizontal dashed lines), are represented in blue and red, respectively. Selected genes are labelled according to the genome annotation of *L. biflexa* strain Patoc1 on MAGE (http://www.genoscope.cns.fr/agc/mage).

**Figure S5: Locus of the cytochrome C oxidase and nitric oxide reductase of the cbb3-type.**

Schematic representation of the loci of gene clusters coding for a cytochrome C oxidase (LEPBIb0057-0064) and a nitric oxide reductase (LEPBIa2952-2955 and LEPBIa2958-2959). The respiratory chain complexes I-V are depicted in a cartoon.

**Figure S6: Schematic representation of the iron uptake and heme metabolism machineries in *L. biflexa*.**

Iron import (LEPBIa2760-2762, *fecA* (LEPBIa1883)), heme oxygenase (*hmuO*, LEPBIa0669), heme import (*hmuRY* (pLEPB0017, pLEPBI0018 and LEPBIa3431-3432), *hemTUVS* (LEPBI0012-0015)) and biosynthesis (*hemHGNELBCA* (LEPBIa1164-1171)), bacterioferritin (*bfr*, LEPBIa1791) machineries are depicted. Red and blue indicate up- and downregulated genes, respectively, with paraquat.

**Figure S7: Orthology inference between *L. biflexa* and *L. interrogans.***

(A) Schematic pipeline for orthology inference determined by OMA version 2.5.0.

(B) Number of total and specific proteins in *L. biflexa* serovar Patoc strain Patoc 1 Paris (in green) or *L. interrogans* serovar Manilae strain L495 (in red). The numbers of orthologous proteins are plotted in violet.

**Figure S8. Prediction of secondary structure of SutR in *L. biflexa.***

Secondary structure of the SutR homolog in *L. biflexa* (LEPBIa1121, Uniprot: B0SN53). Alpha helixes, beta strands and disordered region were predicted with Phyre2.2 using the default parameters. % of secondary structures are indicated and the color gradient corresponds to confidence of prediction.

**Figure S9. Prediction of tertiary and quaternary structures of SutR homologs.**

Tridimensional structure prediction of the monomer or dimer of the SutR homologs in *L. biflexa* Patoc1*, L. interrogans* L495 and *E. coli* K12 with or without metal binding with $Zn^{2+}$. Predictions were obtained from the AlphaFold server (https://alphafoldserver.com/) using only one protein copy and no other entities (A), only one protein copy and $Zn^{2+}$ (B), and two protein copies without or with $Zn^{2+}$ (C). The gradient color indicates the level of confidence for prediction (dark blue: very high, light blue: confident, yellow: low, orange: very low). The predicted template modeling (pTM) score and the interface predicted template modeling (ipTM) score are indicated below each prediction.

**Figure S10. Maximum likelihood phylogeny SutR homologs in *Leptospira spp., L. Illini* and *T. parva*.**

As described in the main Materials and Methods section, the SutR sequence in *L. biflexa* (LEPBIa1121) was used as a query to search SutR homologs in all *Leptospira spp.* and in their closest *Leptospiraceae* relatives: *L. illini* and *T. parva*. Significant hits ($N = 585$) were aligned with MAFFT (L-INS-I algorithm), then tree inference was performed with IQ-TREE v2.4.0 using the LG+F+G4 model (7). The resulting tree was visualized using interactive Tree Of Life (8). Branch support based on ultrafast bootstrap is indicated by a gradient color from low bootstrap in red to maximum bootstrap (100) in black. The red arrow indicates the position of the query sequence. The blue arrow indicates the position of collapsing resulting in Figure 7.

**Figure S11. Conservation of SutR sequence in the *Leptospira* genus.** SutR sequences were aligned in 74 *Leptospira* species with each residue colored by Zappo colors (A) or with identical residues in 100% species highlighted in blue (B). The subclades are indicated on the left and the two domains (HTH and Cupin) are highlighted in (C).

**Figure S12. Genomic synteny of the *sutR* locus across the *Leptospira* genus.**

Genomic neighborhoods of 10 kb (5 kb upstream and 5 kb downstream) surrounding the *sutR* homolog were extracted from 74 *Leptospira* genomes and visualized using clinker v0.0.28. Each horizontal track represents a single genome, with the species name indicated on the left. Colored arrows depict annotated open reading frames, with arrow direction indicating the orientation of transcription. Homologous genes shared between genomes are connected by shaded ribbons, with ribbon color intensity reflecting percent amino acid identity. The *sutR* gene (encoding the HTH-type transcriptional regulator SutR) is highlighted in each genome and is conserved across all species examined.

**Figure S13. Transcriptomes of the Δ*sutR* mutant strain with and without paraquat**

Volcano representations of the differentially expressed genes (DEGs) in the *L. biflexa* Δ*sutR* mutant as compared to the WT strain (A), in the Δ*sutR* mutant exposed to 50 μM paraquat (PQ) as compared to the untreated Δ*sutR* mutant (B), and in the Δ*sutR* mutant exposed to 50 μM PQ as compared to the WT strain exposed to 50 μM PQ (C). Significantly downregulated and upregulated ORFs (with a $|\text{Log}_2\text{FC}|>1$ and $\text{padj}<0.05$), with cutoffs indicated by vertical and horizontal dashed lines, are represented in blue and red, respectively. Selected genes are labelled according to the genome annotation of *L. biflexa* strain Patoc 1 Paris on MAGE (http://www.genoscope.cns.fr/agc/mage).

(D) Overlap between DEGs in the *sutR* mutant and DEGs in the WT strain when exposed to PQ.

(E) On the left, heat map of differential expression (expressed as $\text{Log}_2\text{FC}$) of genes involved in nitrogen metabolism. The heat map gradient color from blue to red indicates low to high $\text{Log}_2\text{FC}$. $\text{Log}_2\text{FC}$ and adjusted p-values are indicated in Tables S4 and S5. On the right, graphical representation of the differentially expressed factors involved in nitrogen metabolism with a description of their role.

**Figure S14. P*sutR* and P*sbp* promoter activities in the WT and Δ*sutR* mutant.**

(A) Transcriptional *gfp* fusions used to test the promoter P*sutR* and P*sbp* (200 bp upstream the ATG codon) activities are represented schematically.

(B) Fluorescence (in arbitrary unit) of the GFP in *L. biflexa* WT and Δ*sutR* strains expressing the transcriptional fusion constructs represented in (A). Statistical analyses were done by a Two-Way Anova with Sidak's multiple comparisons tests (****, p-value<0.0001; ns: non-significant).

**Figure S15. Complementation of *E. coli* Δ*sutR* mutant**

(A) The *sutR* mutant was complemented using the pBAD vector bearing the codon-optimized *sutR* ORF (pBAD::*sutR*, pKC23). Expression of *sutR* was measured by RT-qPCR. Data are means and standard deviations of three technical replicates.

(B) Growth curve of the WT BW25113 parental and Δ*sutR* mutant strains complemented with an empty pBAD24 vector or pBAD*::sutR* (pKC23). The growth was followed in LB medium supplemented with ampicillin (100 µg/mL) and arabinose (0.2%) by the measure of the optical density at 600 nm. Data are mean and SD of three biological replicates. SD is shown as filled area surrounding the curves.

**Figure S16. *SutR* loss in *E. coli* does not affect growth under superoxide or disulfide stress.**

Serial dilutions of *E. coli* BW25113 (WT) and the Δ*sutR* mutant were spotted onto LB agar containing (A) 0, 0.25, 0.5 or 1 mM PQ or (B) 0, 0.1, 0.25 and 0.5 mM diamide. Data are representative of three biological replicates.

### Supplementary Tables

**Table S1. Full set of differentially expressed genes in *Leptospira biflexa* upon exposure to H2O2 or paraquat (PQ).**

**Table S2. Selected differentially expressed genes upon exposure of *Leptospira biflexa* to $H_2O_2$ and paraquat.**

**Table S3. Rank of expression of genes coding for ROS-scavenging enzymes in *L. biflexa* and *L. interrogans* during oxidative stress.**

**Table S4. Full set of differentially expressed genes in *Leptospira biflexa* WT and Δ*sutR* mutant strains upon exposure to paraquat (PQ).**

**Table S5. Subset of differentially expressed genes in *Leptospira biflexa* WT and Δ*sutR* mutant strains upon exposure to paraquat (PQ).**

**Table S6. List of strains used in this study.**

**Table S7. List of plasmids used in this study.**

**Table S8. List of primers used in this study.**

**Table S9. List of *Leptospira* species used in phylogenetic analyses.**
